# Therapeutically Targetable IFN- And EMT-Associated Genes Are Induced in Residual Triple-Negative Breast Cancer Xenografts Following Combination Carboplatin/Docetaxel Treatment

**DOI:** 10.64898/2026.12.22.776153

**Authors:** Abhinaya Ganesan, John D. Landua, Jonathan T Lei, Eric P. Souto, Lacey E. Dobrolecki, Ping Gong, Rajaram Srinivasan, Xingxin Pan, Nidhi Sahni, S. Stephen Yi, Michael T. Lewis

## Abstract

Despite recent advances in targeted treatments for triple-negative breast cancer (TNBC), combination chemotherapy remains the backbone of neoadjuvant treatment. However, resistance is common and patients whose tumors do not achieve pathologic complete response (pCR) have a poor prognosis. We and others previously demonstrated that tumor-initiating cells (TICs) can be intrinsically resistant to selected chemotherapy and targeted therapies and are thus enriched in residual tumors after treatment. Whether TICs are potentially enriched in residual disease following carboplatin and taxane treatment has not been explored. Using STAT1/3-driven fluorescent reporters coupled with single-cell RNA sequencing, we previously identified a 25-gene interferon-associated TIC signature in a subset of TNBC patient-derived xenograft models (PDX) that was validated in clinical samples. To determine whether TICs are enriched following combination carboplatin/docetaxel treatment, we analyzed three TNBC PDX models that showed an apparent complete response yet subsequently progressed after a latency period. Single-nuclei RNA sequencing showed residual tumors across all three PDX models shared common transcriptional signatures, comprised of 120 interferon-associated genes and 208 EMT-associated genes. These shared gene signatures include several druggable targets and therapeutic targeting using a PDX spheroid model demonstrated potent anti-tumor activity. These findings show that TNBC residual disease is characterized by targetable cellular states, providing potential therapeutic strategies to eliminate minimal residual disease and prevent disease progression.

**SIGNIFICANCE:** We demonstrate TIC enrichment in TNBC xenografts in response to combination carboplatin/docetaxel treatment. Further, we identify two major enriched sub-populations showing differential expression of EMT and interferon-associated genes that are therapeutic vulnerabilities.

## INTRODUCTION

Breast cancer is the most commonly diagnosed cancer among women, excluding most forms of skin cancer, and is the second leading cause of cancer-related death in women (1). Triple negative breast cancer (TNBC) tumors lack expression of estrogen receptor (ER), progesterone receptor (PR) and lack amplification and/or overexpression of oncogenic ERBB2/HER2 receptor tyrosine kinase. They represent 10-15% of all breast cancers and can be subdivided into 4-6 subtypes (2,3). Unlike ESR1+ and HER2+ cancer, TNBC largely lacks molecularly targeted therapies (4–6) and therefore combination chemotherapy regimens remain the standard-of-care. Although clinical trial data now support multi-agent regimens of adding targeted agents to a chemotherapy backbone for patients with TNBC (7).

The CALGB40603 trial demonstrated that adding carboplatin or bevacizumab to neoadjuvant chemotherapy (NACT) regimen of paclitaxel, doxorubicin and cyclophosphamide increased pathologic Complete Response (pCR) rates, though relapse-free survival of these patients remains unstudied (8). Similarly, the KEYNOTE-522 trial showed improved pCR rates with the addition of pembrolizumab to combination carboplatin and paclitaxel (7,9). However, even with the current standard-of-care treatment with the KEYNOTE_522 regimen, approximately 40% of patients with TNBC still experience local progression or distant recurrence, with an increase in recurrence risk during the first three years after primary treatment (10–12). Despite several efforts to identify gene signatures predictive of recurrence following chemotherapy, there is a lack of clinically relevant prognostic biomarkers (13–15). This highlights a need to improve our understanding of chemoresistance in TNBC and to identify targetable vulnerabilities to prevent local recurrence and progression.

Tumor-initiating cells (TICs) or “cancer stem cells” (CSC) are a small subpopulation of the tumor that possess the ability to regenerate a tumor upon transplantation that recapitulates the clonally-derived heterogeneity of cell types present in the parental tumor (16). This subpopulation has been theorized to be relatively quiescent and responsible for local progression and recurrence with metastatic disease (17,18). We and others have shown that in clinical samples, TICs are enriched in residual tumors following neoadjuvant docetaxel or anthracycline/cyclophosphamide chemotherapy treatment, indicating an intrinsic resistance to these agents (18,19). Microarray-based bulk mRNA gene expression studies comparing residual versus pre-treatment tumors demonstrated differential expression of genes associated with epithelial-to-mesenchymal (EMT) as well as genes previously associated with TICs (18,19). Despite attempts by us and others to target several of these genes therapeutically, effective treatment remains elusive (20,21).

We recently exploited a lentiviral STAT1/3 signaling reporter shown previously to enrich for TICs in two cell line xenograft (CDX) models of claudin-low TNBC, as well as a STAT1/3-responsive two component lineage tracing system, to identify TIC-enriched subpopulations in untreated CDX and PDX models of basal-like TNBC. These subpopulations represented ∼1% or less of the total cells and were generally quiescent. Using single cell RNA-sequencing (scRNA-seq) we identified a unique 25-gene IFN-associated TIC signature not previously captured by bulk RNA-seq analyses (22). Given the intrinsic resistance of TICs to multiple chemotherapeutics, we sought to examine the presence of these cells in additional PDX models of basal-like TNBC that showed local progression after becoming non-palpable from treatment with combination carboplatin/docetaxel treatment. In line with previous studies (19,23), we anticipated that these additional models would contain cells with differential EMT-associated gene expression.

Based on our previous work, we hypothesized that following combination carboplatin/docetaxel treatment residual tumors would be enriched for cells expressing the IFN-associated TIC signature, and that these TICs would also show induction of EMT-associated genes. However, using single nuclei RNA sequencing (snRNA-seq) of untreated and residual tumors, we instead observed two distinct subpopulations, one characterized by induction of EMT-associated genes and another by enhanced expression of interferon-associated genes. These results suggest a degree of phenotypic plasticity or treatment-induced adaptation in residual tumors that might be targetable therapeutically.

## RESULTS

### Identification of TNBC models of local progression

We recently completed a PDX-based chemotherapy treatment study evaluating single agent carboplatin, single agent docetaxel or the combination (24). Of the 49 TNBC PDX lines in the study, we identified multiple models with non-palpable tumors after treatment with four weekly cycles of the respective regimens that subsequently regrew at the orthotopic sites. The time to regrowth or progression of docetaxel-treated tumors were more rapid than that of carboplatin-treated tumors, with no difference in the time to progression of combination treated tumors versus carboplatin-treated tumors (Supp Fig 1). Since combination carboplatin plus taxane is the KEYNOTE-522 regimen, we focused on PDX tumors treated with this regimen. Of the 25 PDX models shown to have one or more non-palpable tumors that progressed after completion of combination carboplatin/docetaxel treatment, BCM-4272, BCM-4013 and BCM-15166 displayed high rates of apparent complete response to treatment, as well as high rates of local progression (Figure 1A, 1B). To determine the effect of combination chemotherapy on cell state as a function of treatment, we performed single nuclei RNA sequencing (snRNA-seq) of untreated and residual snap frozen tumors.

**Figure 1.**
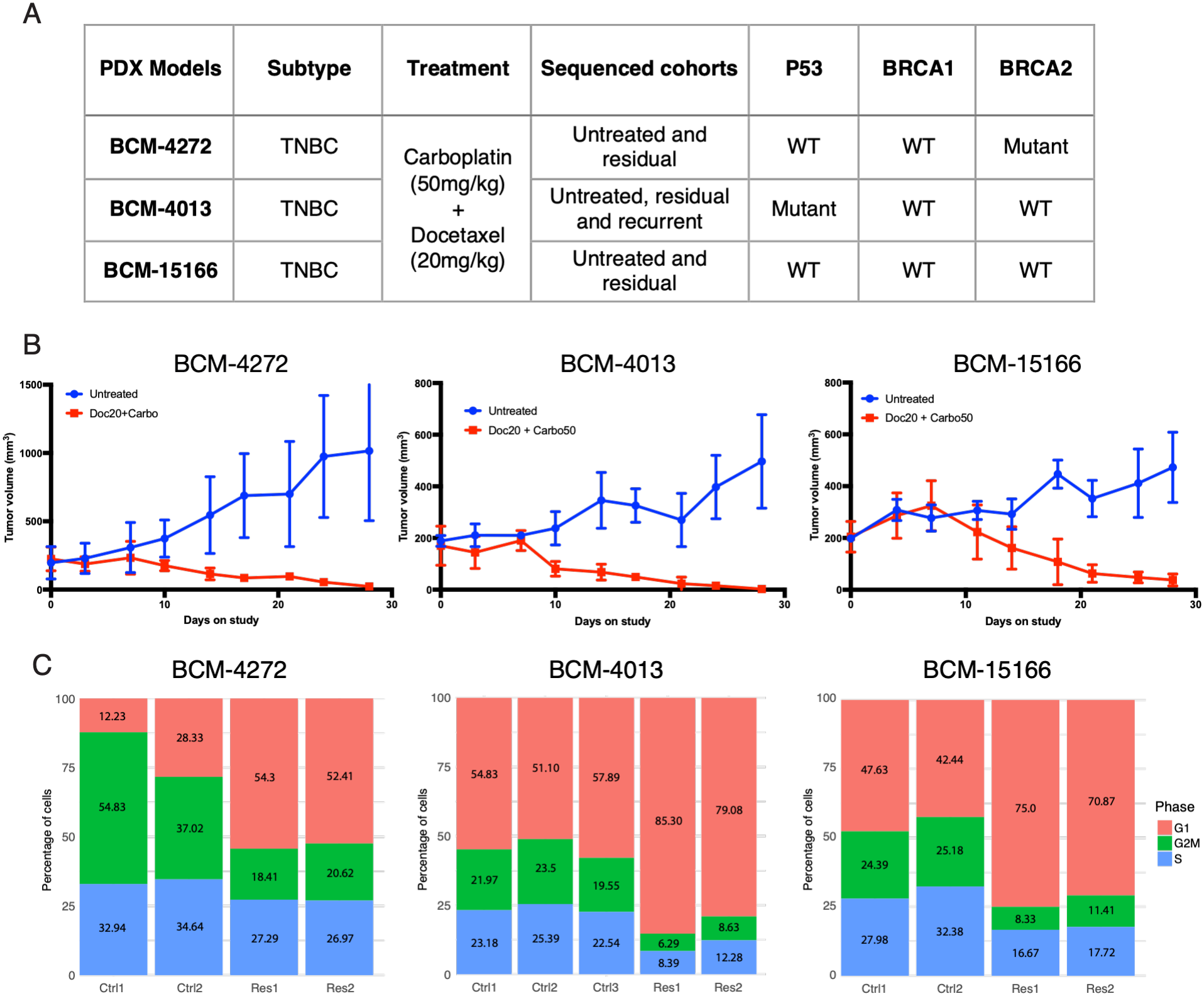
Experimental design for sequencing of progressive PDX models. A) Information of xenografts used in this study. B) Growth curves of tumor volumes collected for the duration of the treatment. D) Bar charts illustrating the proportion of cells in each cell phase within each sequenced sample.

Previous studies showed that following chemotherapy treatment, cells can exist in a non-cycling quiescent state and remain dormant for extended periods of time (25). As our PDX models remain in the residual state for a prolonged period prior to progression, we hypothesized that majority of residual tumor cells would be in a non-cycling state. To test this hypothesis, we used the CellCycleScoring function in Seurat. The function classifies cell cycle states of the analyzed cells by assigning a quantitative score for G1, G2/M and S phase of cell cycle. In untreated tumors, over 75% of BCM-4272, ∼50% of BCM-4013 and ∼50% of BCM-15166 tumors showed active cell cycling represented by G2/M and S phase cells. In contrast only ∼40% of BCM-4272, ∼20% of BCM-4013 and ∼25% of BCM-15166 residual tumors are represented by actively cycling cells (Figure 1C).

### Interferon-associated TIC signature is differentially expressed in a small cluster of some but not all untreated tumors

We showed previously that a subset of primary TNBC tumors contained a TIC subpopulation which differentially expressed a 25 gene IFN-associated TIC signature. In particular, a subpopulation of untreated BCM-4272 tumors were enriched for the interferon-associated TIC signature and also exhibited TIC properties (22). To confirm that untreated tumors of BCM-4272 contained the TIC subpopulation, and to determine whether BCM-4013 and BCM-15166 also contained this population, we sequenced two untreated BCM-4272 tumors, three untreated BCM-4013 tumors and two untreated BCM-15166 tumors. Sequenced samples of each PDX were merged for analysis and non-cycling cells were visualized using Uniform Manifold Approximation and projection (UMAP) plots (Figure 2A). Sample identity was overlayed on the UMAP to visualize their representation across the different clusters (Figure 2B).

**Figure 2.**
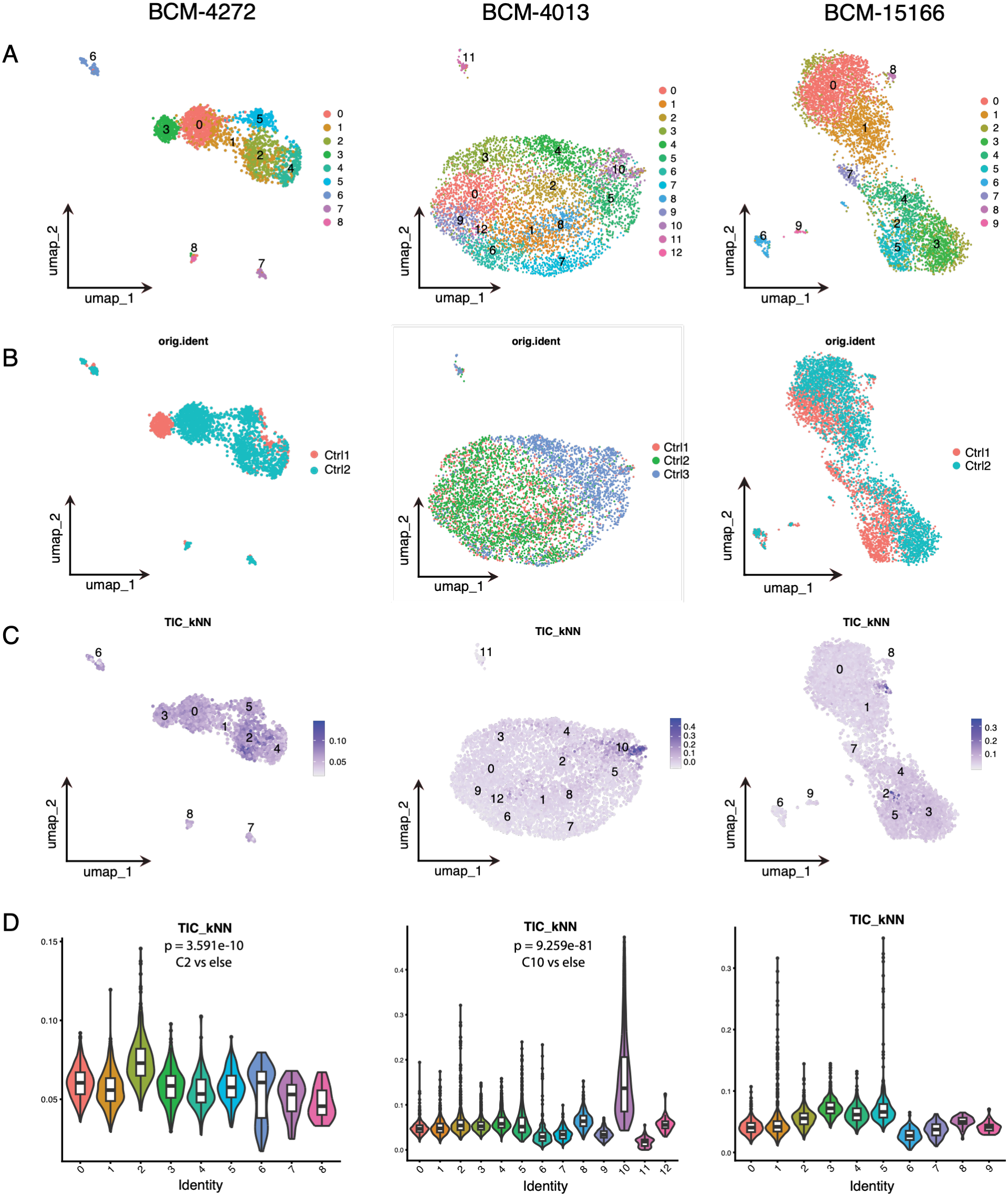
Interferon-associated TIC signature is differentially expressed in a small cluster of untreated tumors. A) Single nuclei sequencing was performed on untreated tumors of BCM-4272, BCM4013 and BCM-15166 by using 10x Genomics. Each xenograft was clustered and visualized using a UMAP plot. B) UMAP with sample identity overlaid on the plot. C) Feature plots for the expression of interferon-related TIC signature in BCM-4272, BCM-4013 and BCM-15166. D) Violin plots illustrating the expression of the TIC signature in each cluster, indicated as a TIC score. The statistical significance was calculated using a two-sided Wilcoxon test.

Using normalized expression of our 25 gene IFN-associated TIC signature we assigned TIC scores and visualized expression of the TIC score on the UMAPs using the FeaturePlot() function (Figure 2C). Cluster 2 in BCM-4272 ( *P* = 3.59 e^-10^) and Cluster 10 in BCM-4013 (*P* = 9.259 e^-81^) showed elevated expression of the TIC score, indicating these clusters represent the TIC population (Figure 2D). In BCM-15166 we did not observe a significant enrichment of TIC score expression in a particular cluster. However, portions of cluster 1 and cluster 5 showed higher TIC score expression compared to other cells on the UMAP. This indicated that BCM-15166 does not contain a singular TIC-like cluster, but that a very small proportion of the untreated tumors show elevated TIC signature expression (Figure 2D).

To explore the observed heterogeneity of this TIC-like subpopulation in a wider context, we evaluated five additional TNBC PDX models from an independent data set. They were sequenced using the 10x Flex protocol for single nucleotide sequencing and a TIC score was assigned based on expression of the 25-gene signature (Supp Fig 2A). The feature plots showed that in BCM-3107, BCM-3611 and HCI-024 a single cluster was enriched for TIC signature expression relative to other clusters, and in HCI-023 both clusters 2 and 4 displayed enriched expression. However, none of the clusters in BCM-3904 showed TIC score enrichment, supporting our observation of TIC heterogeneity in TNBC (Supp Fig 2B). These results show our TIC signature identifies distinct cell states in some, but not all, TNBC PDX models consistent with the heterogeneity of clinical subtypes.

### Cells expressing the interferon-associated TIC signature are enriched in the residual tumors

Having identified the candidate TIC population in the untreated tumors, we investigated whether there was enrichment of the TIC signature in the residual samples after treatment. In all three PDX models we sequenced two residual tumors that were obtained after four weekly cycles of combination treatment with carboplatin and docetaxel. The sequenced residual tumors of each PDX were merged for analysis, non-cycling cells were visualized using UMAPs (Figure 3A) and overlayed with sample identity (Figure 3B). BCM-4272 residual tumors showed enrichment of the interferon-associated TIC signature in Cluster 0, Cluster 3 and Cluster 6 (Figure 3C). However, in BCM-4013 and BCM-15166 residual tumors, we observed elevated expression of TIC score across the UMAP indicating majority of the residual tumors in these models were largely characterized by the TIC signature.

**Figure 3.**
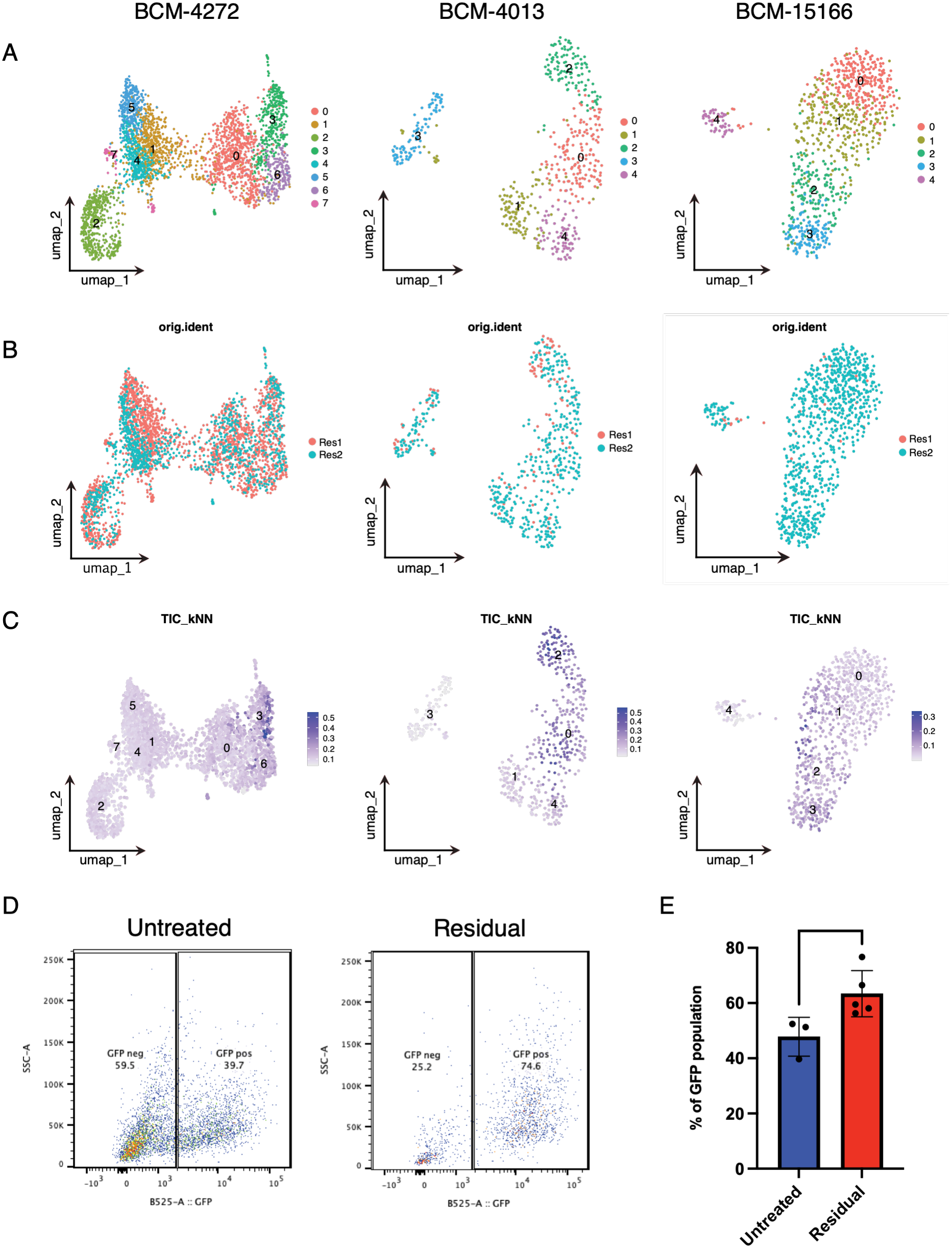
The residual tumors show enrichment of the interferon-associated TIC signature. A) Sequenced residual tumors of each xenograft were clustered and visualized using a UMAP. B) UMAP visualization with sample identity. C) Feature plots showing enrichment of interferon-associated TIC signature across residual tumors. D) Representative gating panels of untreated and residual samples with B525 (GFP cells) and side scatter (SSC). E) Proportion of GFP+ cells in untreated and residual tumors of BCM4272:4M67-GFP following combination treatment with four cycles of Carboplatin (50mg/kg) and Docetaxel (30mg/kg), measured using flow cytometry. Mann-Whitney test performed to calculate statistical significance, *, *P* < 0.05.

To test the enrichment of TICs in residual tumors experimentally we used a previously validated STAT reporter-tagged BCM-4272 model in which we have shown that the STAT signaling-responsive GFP+ population behaves as TICs and are characterized by the expression of the 25-gene interferon-associated TIC signature (22). We treated this model with the combination chemotherapy treatment protocol (Supp Fig 3A and 3B). The untreated and residual tumors were harvested and evaluated using analytical flow cytometry to quantify the GFP+ TIC population. We observed a significant increase (*P* < 0.05) of GFP+ cells in the residual tumors in comparison to the untreated tumors (Fig 3D and 3E).

To evaluate transcriptional changes between untreated and residual tumor states, we merged the untreated and residual tumors into a combined analysis. Each PDX model was analyzed independently with the Seurat pipeline and the non-cycling cells were separated using the subset() function. Data from non-cycling cells were visualized using UMAP plots and the sample information was overlayed on the UMAPs (Figure 4A and 4B). Residual tumor cells from BCM-4272 clustered independently from the untreated tumor cells indicating that they were in a distinct transcriptional state. However, in BCM-4013 and BCM-15166, there was considerable overlap of untreated and residual tumors with few distinct clusters represented only in residual tumors (Figure 4B). To identify the clusters that were overrepresented in the residual tumors we visualized the percent representation of each cluster within each sample (Figure 4C). Residual BCM-4272 tumors are primarily represented by cluster 0, cluster 1, cluster 3 and cluster 4. Similarly, residual BCM-4013 tumors were represented by cluster 4 and cluster 5, and residual BCM-15166 tumors were represented by cluster 4 and cluster 6 (Figure 4D).

**Figure 4.**
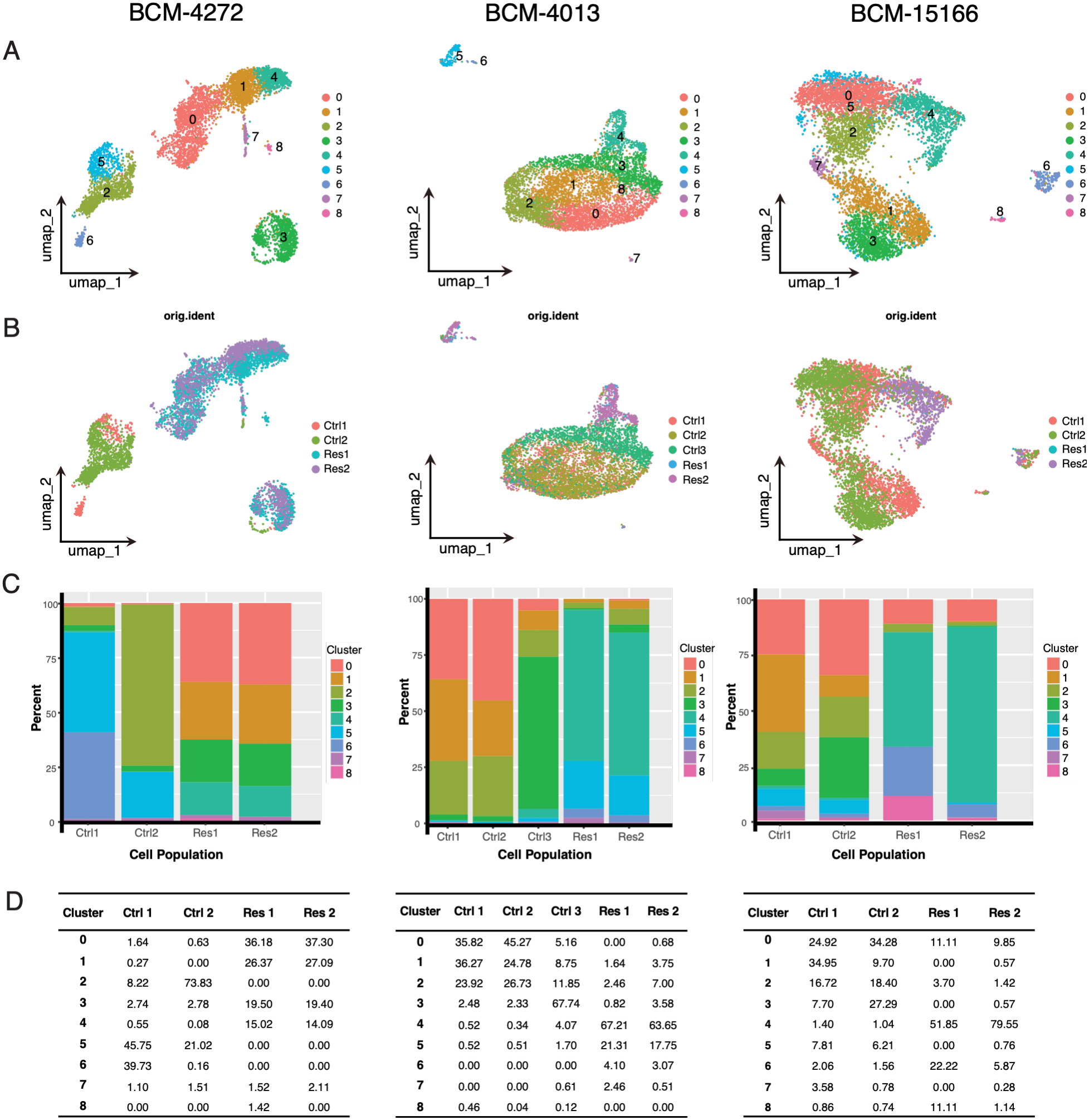
Residual tumors are identified by unique clusters. A) The untreated and residual tumors of each xenograft were merged for analysis, clusters and visualized using UMAP plot. B) UMAP visualization with sample identity. C) Stacked bar plot illustrating the distribution of UMAP clusters in each sequenced sample. D) Table depicting percentage of cells in each cluster.

Similarly, the cycling cells were clustered and visualized as UMAP plots (Supp Fig 4A). The observed separation of BCM-4272 residual tumors from untreated tumors was maintained in the cycling cells and cycling cells of BCM-4013 and BCM-15166 clustered in similar patterns to the non-cycling cells (Supp Fig 4B). The cluster representation across each sample was visualized and quantified (Supp Fig 4C and 4D).

### Both an Interferon-associated TIC signature and an EMT-associated signature are differentially expressed in distinct clusters of cells in residual tumors

To understand the biological nature of each cluster we performed gene set enrichment analysis (GSEA) using differentially expressed genes in each cluster relative to all other cells. BCM-4272_0 (Cluster 0), BCM-4013_4 (Cluster 4) and BCM-15166_4 (Cluster 4) clusters that predominantly represented the residual tumor cells showed enrichment for interferon alpha and interferon gamma response consistent with the known TIC population in untreated BCM-4272 tumors (Figure 5A).

**Figure 5.**
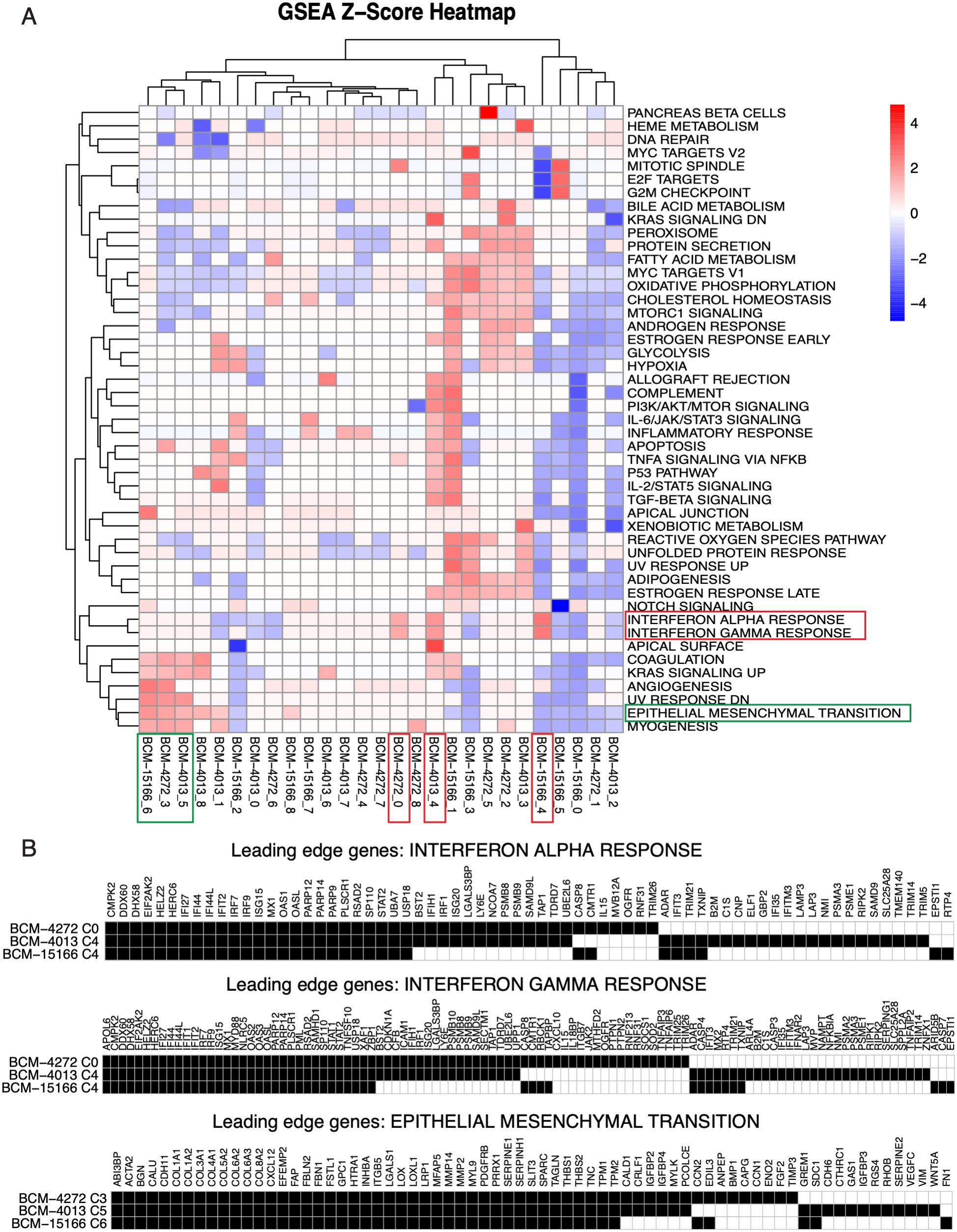
IFN response genes and EMT pathway are upregulated in residual tumor clusters. A) Gene set enrichment analysis was performed for all three PDX models and visualized as a combined heatmap. GSEA was performed using the Hallmark 50 pathways. B) Leading edge genes of BCM-4272 Cluster 0, BCM-4013 Cluster 4 and BCM-15166 Cluster 4 for interferon alpha response and interferon gamma response pathways, and leading edge genes of BCM-4272 Cluster 3, BCM-4013 Cluster 5 and BCM-15166 Cluster 6 for the EMT pathway. Black squares denoting presence of gene in leading edge.

To identify the core genes driving the enrichment, we performed leading edge gene analysis. Comparison of the leading-edge genes across the three clusters revealed substantial overlap for Interferon Alpha response (25 genes) and Interferon Gamma response pathway (34 genes) (Figure 5B). Amongst the other clusters representing the residual tumors cells, BCM-4272_3 (Cluster 3), BCM-4014_5 (Cluster 5) and BCM-15166_6 (Cluster 6) showed enrichment of EMT-associated genes (Figure 5A). We performed leading edge gene analysis for these 3 clusters to assess the degree of similarity in the core genes and observed significant shared genes in the leading edge with 43 shared genes (Figure 5B). GSEA heatmap of cycling cells also showed that clusters predominantly representing residual tumors were upregulating interferon alpha response, interferon gamma response and EMT transition pathways (Supp Fig 5). These results highlight that in all three PDX tumors the residual tumor population show transcriptional similarities at the gene level.

To understand the similarities between the residual EMT clusters further we intersected the differentially expressed genes in BCM-4272_3, BCM-4014_5 and BCM-15166_6 and performed Fisher’s exact test for significance (Figure 6A). BCM-4272_3 and BCM-4013_5 shared 314 genes, BCM4013_5 and BCM-15166_6 shared 268 genes, and BCM-15166_6 and BCM-4272_3 shared 256 genes. Across the three EMT clusters, we identified 208 overlapping genes (p=3.4e-307) (Figure 6A). Over representation analysis (ORA) of the 208 genes against the MSigDB Hallmark gene set and confirmed that majority of these genes contribute to the EMT pathway (Figure 6B).

**Figure 6.**
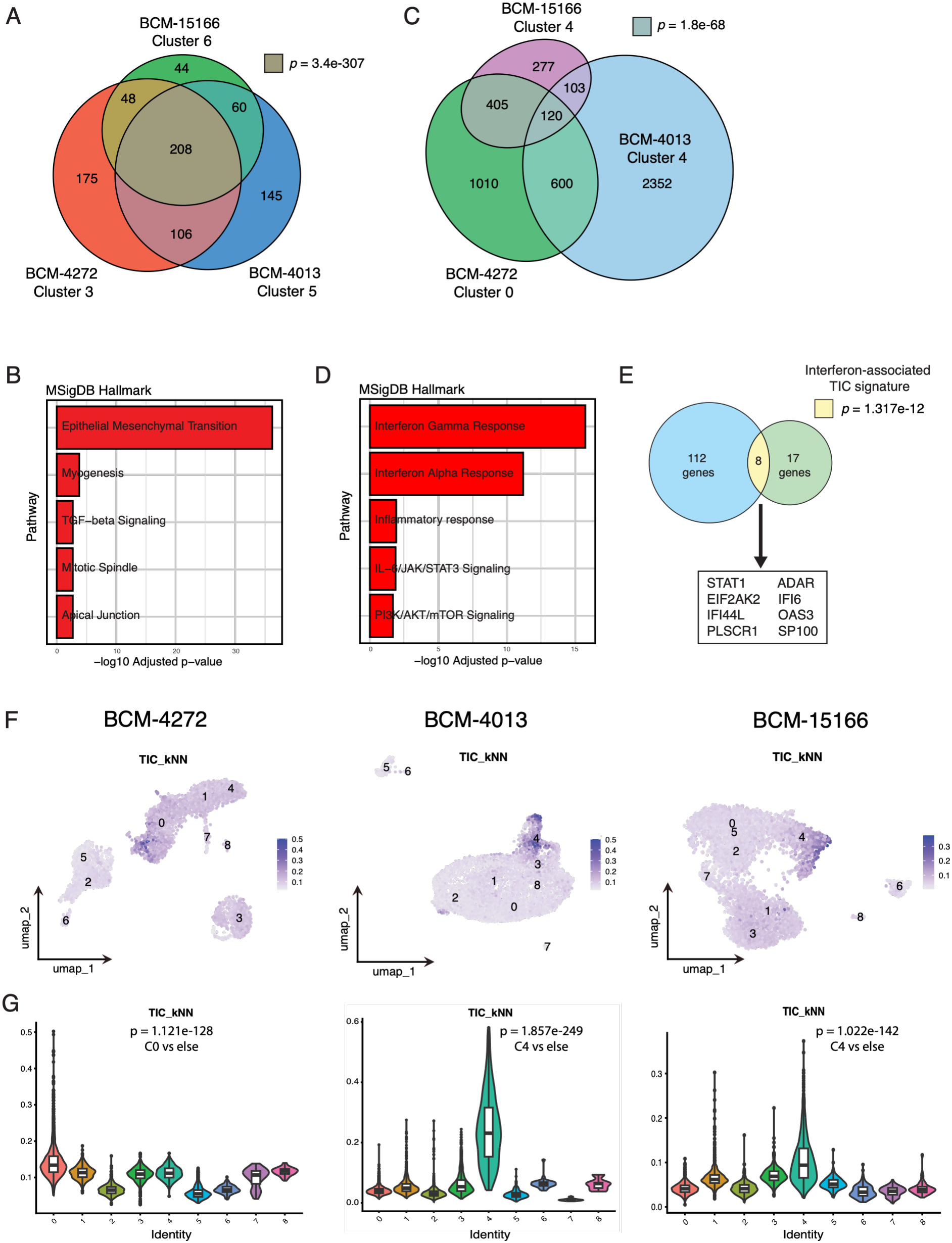
Shared transcriptional signatures of residual tumor clusters. A) Intersection of upregulated genes in EMT clusters reveals 208 shared genes (p=3.4e^-307^). B) Overrepresentation analysis of shared EMT genes. C) Overlap of the upregulated IFN response clusters reveals 120 shared genes (p=1.8e^-68^). D) Overrepresentation analysis results of the overlapping 120 genes. E) Interferon-associated TIC signature genes are shared with the candidate residual clusters (p=1.317e^-12^). Statistical significance was calculated using Fishers exact test. F) Overlaying normalized gene expression of interferon associated TIC signature genes over the UMAP. G) Violin plot showing TIC signature expression across each cluster. The statistical significance was determined using a two-sided Wilcoxon test.

We also overlapped the differentially expressed genes of the IFN clusters in BCM-4272_0, BCM-4013_4 and BCM-15166_4. The results showed that BCM-4272_0 and BCM-4013_4 shared 720 genes (p=1.9e-156), BCM-4013_4 and BCM-15166_4 shared 223 genes (p=1.4e-23) and BCM-15166_4 and BCM-4272_0 shared 525 genes (p=0e-00) (Figure 6C). The intersection of the three clusters was represented by 120 genes (p=1.8e-68) and ORA of these genes against the REACTOME database confirmed that these genes primarily contribute to interferon alpha/beta signaling (Figure 6D).

To determine whether the 120 genes upregulated in the residual IFN clusters were similar to our TIC signature we performed an overlap of these two gene lists. We observed that 8 genes overlap between our published IFN-associated TIC signature, and the genes observed in the residual IFN clusters (p=1.317e-12) (Figure 6E). The shared genes were STAT1, EIF2AK2, IFI44L, PLSCR1, ADAR, IFI6, OAS3 and SP100.

To investigate the expression of the TIC signature genes in the residual tumors further we charted feature plots of the 25-genes. We then assigned a TIC score to the cells based on the normalized expression of the 25-gene signature (Figure 6F). In all three models, the IFN residual clusters BCM-4272_0, BCM-4013_4 and BCM-15166_4 had a significantly higher TIC score compared to all other clusters (Figure 6G). These results indicate that the residual clusters enriched for interferon alpha and interferon gamma response in these models consistent with an enrichment of TIC.

### Targeting STAT1/2 mediated interferon signaling inhibits STAT-responsive cells in TNBC PDX spheroids

To identify potential therapeutic targets in the induced IFN- and EMT-associated gene sets, we performed drug target annotation of the 120 genes shared amongst the IFN residual clusters and 208 shared genes of EMT residual cluster. The druggable targets were categorized into tiers based on approval status for oncology and other clinical indications, and include targets under pre-clinical and clinical investigation (26) (Figure 7A). The annotation identified 13 druggable targets in the shared Interferon signature (Table 1) and 27 targets in the shared EMT signature (Table 2, Figure 7B). Identified targets also include genes that were not linked to existing drugs but contain domains frequently targeted by small molecular inhibitors, nominating them as candidates for future drug development. In addition, several markers are encoded membrane proteins that could represent targets for antibody-based therapies, antibody-drug conjugates, or T cell directed therapies, pending validation of their cell surface expression. Thus, our analysis identified candidate targets spanning multiple therapeutic modalities.

**Figure 7.**
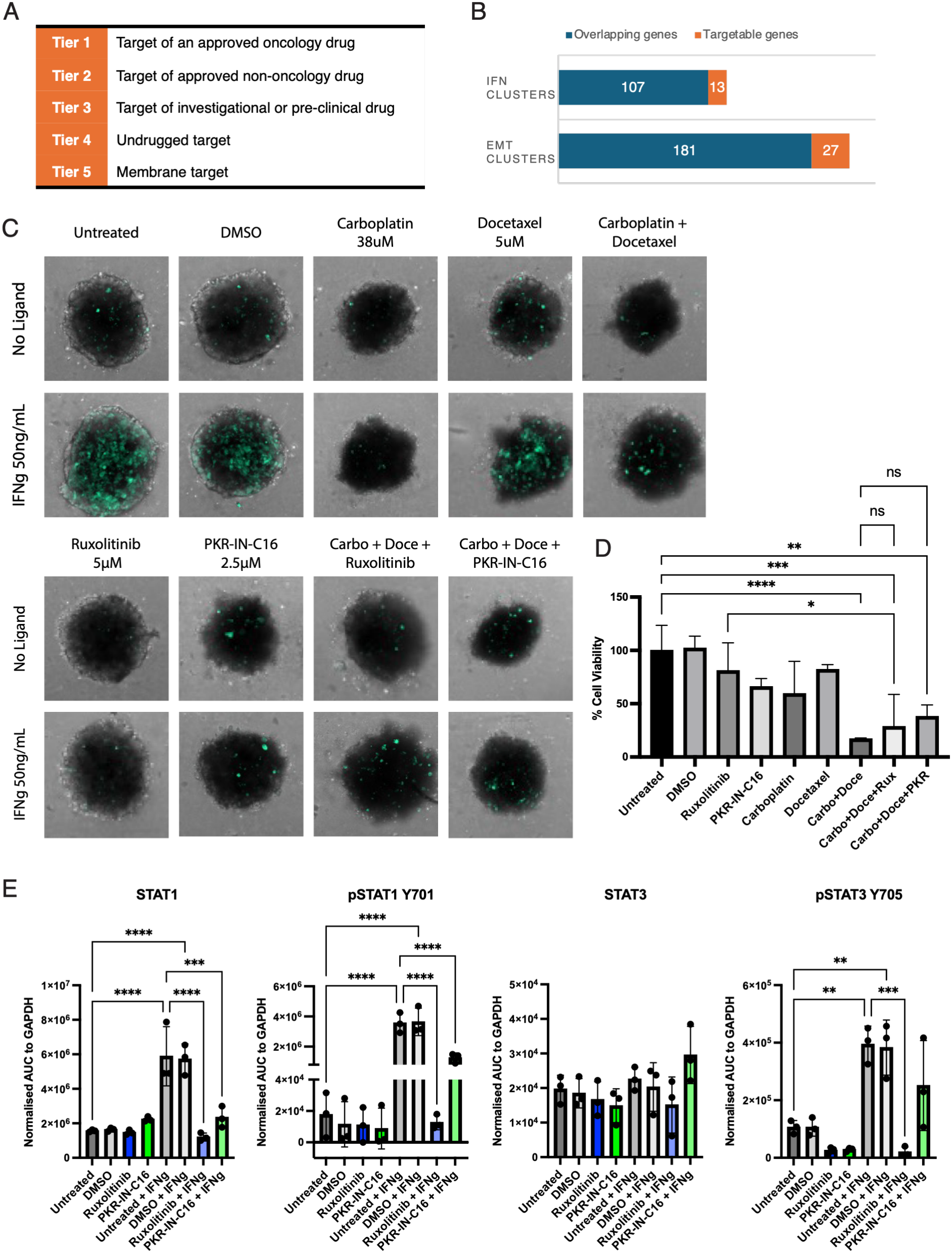
Inhibiting STAT1/2 mediated interferon signaling to target TICs. Drug target annotation was performed on overlapping genes of IFN residual clusters and EMT residual clusters. A) Tiers of drug targets used for identifying druggable targets in overlapping gene lists. B) Shared genes in candidate residual clusters include several druggable targets. C) Confocal microscopy of BCM-4272:4M67-GFP spheroids. D) MTS assay to determine cell viability of spheroids following 7 days of treatment measured at 490nm. F) Protein quantification of STAT1, pSTAT1 Y701, STAT3 and pSTAT3. Statistical significance was calculated using one-way ANOVA and Tukey’s pairwise comparison, **, *P* < 0.005; ***, *P* < 0.0005; ****, *P* < 0.0001.

**Table 1.** Drug targets of shared genes of Interferon response clusters. Among the 120 shared interferon response genes, drug target annotation identified 13 targetable markers.

|  | **Gene** | **Gene name** | **Drug Tier** | **Drug name** |
|---|---|---|---|---|
| **IFN cluster overlap** | TYMP | Thymidine Phosphorylase | T1 | Tipiracil |
|  | NECTIN4 | Nectin Cell Adhesion Molecule 4 | T1 | Enfortumab vedotin |
|  | NFKB2 | Nuclear Factor Kappa B Subunit 2 | T2 | Glycyrrhizic acid, SC-236 |
|  | EIF2AK2 | Eukaryotic Translation Initiation Factor 2 Alpha Kinase 2 | T3 | Indirubin derivative E804, PKR inhibitor |
|  | GABRE | Gamma-Aminobutyric Acid Type A Receptor Subunit Epsilon | T3 | Fludiazepam |
|  | PTPN1 | Protein Tyrosine Phosphatase Non-Receptor Type 1 | T3 | HPN |
|  | MCL1 | MCL1 Apoptosis Regulator, BCL2 Family Member | T4 | NA |
|  | AKR1A1 | Aldo-Keto Reductase Family 1 Member A1 | T4 | NA |
|  | MAST2 | Microtubule Associated Serine/Threonine Kinase 2 | T4 | NA |
|  | ITGB8 | Integrin Subunit Beta 8 | T4 | NA |
|  | STK3 | Serine/Threonine Kinase 3 | T4 | NA |
|  | PTPRK | Protein Tyrosine Phosphatase Receptor Type K | T5 | NA |
|  | DCBLD2 | Discoidin, CUB And LCCL Domain Containing 2 | T5 | NA |

**Table 2.** Drug targets of shared EMT genes. Shared genes among the EMT pathway clusters include 27 druggable targets identified by drug target annotation.

|  | **Gene** | **Gene name** | **Drug Tier** | **Drug name** |
|---|---|---|---|---|
| **EMT cluster overlap** | PDGFRB | Platelet Derived Growth Factor Receptor Beta | T1 | Becaplermin, Sorafenib, Sunitinib, Cediranib and more. |
|  | COL3A1 | Collagen Type III Alpha 1 Chain | T2 | Collagenase clostridium histolyticum |
|  | COL1A1 | Collagen Type I Alpha 1 Chain | T2 | Collagenase clostridium histolyticum, Vonicog alfa, Von Willebrand factor human |
|  | UGCG | UDP-Glucose Ceramide Glucosyltransferase | T2 | Miglustat, Eliglustat |
|  | ACTN1 | Actinin Alpha 1 | T2 | Human calcitonin |
|  | MMP2 | Matrix Metallopeptidase 2 | T3 | AZD6605, Marimastat, SB-3CT |
|  | MMP14 | Matrix Metallopeptidase 14 | T3 | Marimastat |
|  | CCN2 | Cellular Communication Network Factor 2 | T3 | Pamrevlumab |
|  | CXCL12 | C-X-C Motif Chemokine Ligand 12 | T3 | Olaptesed Pegol, LIT-927 |
|  | INHBA | Inhibin Subunit Beta A | T3 | Garetosmab, STM 434 |
|  | RTN4 | Reticulon 4 | T3 | Ozanezumab |
|  | NRP2 | Neuropilin 2 | T3 | ATYR1923 |
|  | MAP3K20 | Mitogen-Activated Protein Kinase Kinase Kinase 20 | T3 | ZAK inhibitor 6p |
|  | CSNK1D | Casein Kinase 1 Delta | T3 | D4476, IC261 |
|  | MFAP4 | Microfibril Associated Protein 4 | T4 | NA |
|  | ANGPTL2 | Angiopoietin Like 2 | T4 | NA |
|  | LOXL3 | Lysyl Oxidase Like 3 | T4 | NA |
|  | TNC | Tenascin C | T4 | NA |
|  | ATP2A2 | Atpase Sarcoplasmic/Endoplasmic Reticulum Ca2+ Transporting 2 | T4 | NA |
|  | THRA | Thyroid Hormone Receptor Alpha | T4 | NA |
|  | FER | FER Tyrosine Kinase | T4 | NA |
|  | ITGB5 | Integrin Subunit Beta 5 | T4 | NA |
|  | P4HB | Prolyl 4-Hydroxylase Subunit Beta | T4 | NA |
|  | NMT1 | N-Myristoyltransferase 1 | T4 | NA |
|  | ANTXR1 | ANTXR Cell Adhesion Molecule 1 | T5 | NA |
|  | LRP1 | LDL Receptor Related Protein 1 | T5 | NA |
|  | PLPP3 | Phospholipid Phosphatase 3 | T5 | NA |

Given that targeting EMT has been studied extensively as a process driving TIC behavior, we decided to focus on the IFN-associated genes as targetable candidates. Among the 13 potentially targetable IFN-associated genes, we chose EIF2AK2 (also known as PKR) as our first target as it is shared between the IFN-induced residual tumor population and our previously published interferon-associated TIC signature. Also, growing evidence implicates translation as a key driver in breast and other cancers making it a viable target (27). Thus, we chose the EIF2AK2 inhibitor, PKR-IN-C16, which impairs STAT phosphorylation (28,29). As a means to broadly target the STAT-mediated interferon signaling population, we chose a pan-JAK inhibitor, Ruxolitinib, which impairs JAK1/2 mediated phosphorylation of STAT proteins (30,31).To test the efficacy of the targeted agents in inhibiting the STAT-responsive GFP+ population, we developed a PDX-derived spheroid culture system using 4M67-GFP reporter tagged BCM-4272 tumors. We tested if the addition of targeted therapeutics could inhibit the STAT-signaling TIC population and enhance the efficacy of combination chemotherapy in the spheroids.

To assess whether treatment selectively inhibited the GFP+ population we performed confocal microscopy on PDX-derived spheroids treated with Carboplatin (38uM), Docetaxel (5uM), Ruxolitinib (5uM), PKR-IN-C16 (2.5uM) or their combinations (Figure 7C). Spheroids were also treated with IFNg (50ng/ml) following drug treatments to stimulate the STAT-responsive GFP+ cells. In the untreated and vehicle (DMSO) treated spheroids we observed small population of GFP+ cells and treatment with IFNg showed an activation of STAT-responsive cells. Interferon addition to carboplatin treated spheroids did not show an induction of GFP+ cells indicating an effective inhibition of STAT responsive cells. However, the docetaxel treated spheroids showed an enhanced expression of GFP following treatment with IFNg. This pattern of activation of GFP+ cells was also observed in a less pronounced manner with the combination chemotherapy treatment of carboplatin and docetaxel. Both the targeted therapeutics, Ruxolitinib and PKR-IN-C16 showed effective inhibition of the STAT-responsive population and treatment with IFNg after addition of the targeted agents to the combination chemotherapy treatment prevented the induction of GFP+ cells by docetaxel.

To assess the effects of treatment on overall spheroid viability we assessed the cytotoxicity of these treatments by MTS assay (Figure 7E). Ruxolitinib and PKR-IN-C16 did not show a significant reduction of cell viability in comparison to the untreated or vehicle treated spheroids. Carboplatin treatment showed a ∼40% decrease in cell viability and we observed ∼30% decrease of cell viability in docetaxel treated spheroids. Combination treatment with carboplatin and docetaxel showed a significant reduction in cell viability of ∼70%. Addition of targeted agents, Ruxolitinib or PKR-IN-C16, to the combination chemotherapeutic treatment did not contribute to a significant change in cell viability compared to the carboplatin/docetaxel treated group.

To confirm that observed effects of Ruxolitinib and PKR-IN-C16 on the STAT-responsive population reflects on-target inhibition of STAT signaling, we performed capillary-based protein quantification of treated spheroids for STAT1, pSTAT1, STAT3 and pSTAT3 (Figure 7F). We did not observe significant changes in STAT1 expression of treated spheroids compared to the untreated and vehicle treated spheroids. IFNg treatment showed an increase in STAT1 expression in untreated and vehicle treated spheres, however, the Ruxolitinib and PKR-IN-C16 treatment maintained baseline STAT1 expression. The untreated and vehicle treated spheroids showed a significant enrichment of pSTAT1 expression after IFNg treatment whereas Ruxolitinib treatment inhibited this activation consistent with inhibition of the JAK1/2 mediated STAT signaling. There were no significant changes in STAT3 expression across the different treatments however, Ruxolitinib treatment showed significant inhibition of STAT3 phosphorylation following IFNg treatment. Though PKR-IN-C16 showed inhibition of STAT-responsive GFP+ cells (Figure 7C) and significant inhibition of STAT1 phosphorylation, we did not observe significant inhibition of STAT3 phosphorylation. Together, these results demonstrate that the targeted agents, Ruxolitinib and PKR-IN-C16, preferentially inhibit STAT-responsive GFP+ population in PDX spheroids and reduce cell viability through on-target inhibition of STAT1 and STAT3 phosphorylation.

## DISCUSSION

Recent advances in TNBC treatment regimens have improved outcomes for a subset of patients, most notably the addition of pembrolizumab to neoadjuvant chemotherapy (7,9) and the use of Olaparib in patients with germline BRCA1/2 mutations (32). However, in approximately 40% of patients, therapy does not result in pathologic complete response, leaving these individuals at an increased risk of recurrence (10–12). Despite active clinical investigation, the biological characteristics of residual disease following chemotherapy remain poorly understood. This highlights a critical gap in knowledge which has prevented development of targeted therapeutics to prevent recurrence. In this study, by employing single-cell sequencing of locally recurrent PDX models, we characterize the transcriptional landscape of residual tumors and identify therapeutically targetable markers.

Across all models, a majority of the residual tumor cells were in a non-cycling, quiescent state. This is consistent with the clinical course of TNBC patients where relapse can occur after prolonged periods of dormancy (10). As expected based on our previous work (19), we also observed enrichment of EMT-associated genes in residual tumors. EMT has been broadly implicated in TNBC biology, contributing to stemness, chemoresistance and metastatic potential of breast cancer (33,34). The presence of an EMT-high population in residual disease is consistent with the role of EMT in facilitating survival of tumors following chemotherapy (35,36).

Unexpectedly, we also showed that interferon-associated gene expression was strongly enriched in 60-70% of residual tumor cells across all three PDX models. Interferon signaling has been extensively studied, with greater understanding being gained in its paradoxical role in cancer. It’s role in driving tumor cell immune evasion and tumor progression contrasting with its role in promotion of anti-tumor immune responses in the microenvironment (37,38). Prior research has primarily focused on IFN signaling in the immune and stromal compartments of the tumor microenvironment. The observed enrichment supports a tumor-intrinsic origin of IFN-associated program. Our finding therefore raises the possibility that induction of IFN-associated genes represents a tumor-intrinsic survival mechanism enabling persistence despite otherwise effective chemotherapy and warrants further investigation in immune competent systems.

A recent study investigating the transcriptional heterogeneity of TNBC using single-cell RNA-seq identified an “inflamed” subpopulation driven by genomic instability enriched in residual tumors following doxorubicin/cyclophosphamide treatment, similar to our findings of an interferon-signaling enriched population after combination carboplatin/docetaxel (39). Another in vitro study identified an interferon-related DNA damage resistance signature (IRDS) predictive of resistance to chemotherapy in breast cancer cell lines (40). Similar observations were also made by other groups studying colorectal cancer and high-grade serous ovarian cancer where post-treatment samples were characterized by interferon-stimulated gene programs (41,42). Collectively, these findings are consistent with our observations that treatment resistant tumor-initiating cells are characterized by enriched interferon signaling.

Contrary to our expectation that the IFN and EMT programs would be induced in the same cells in residual tumors, the IFN-signaling and EMT-associated subpopulations were unique and coexisted within the residual tumor. Previous studies have shown that IFN signaling can induce EMT signaling and promote migration in human papillary thyroid cancer cells (43), as well as promote EMT transition through PI3K/AKT/mTOR signaling in various cancer cell lines (44), suggesting a potential influence of the residual IFN signaling population on the EMT expressing subpopulation in our study. Similarly, studies of lung cancer models have implicated potential interaction of EMT cells with interferon signaling receptors (45). Based on these studies, we hypothesize a potential interaction between the IFN- and EMT-signaling subpopulations in the residual tumors of TNBC.

Our identification of distinct but co-existing IFN signaling and EMT associated cell populations in the residual tumor provides rationale for integration of molecular surveillance with characterization of treatment persistent tumor states. Tumor informed ctDNA assays, such as Signatera, have shown the benefits of detecting molecular relapse before clinically apparent recurrence in breast cancer, including TNBC (46). However, detection of molecular disease does not provide insight into therapeutic vulnerabilities in surviving tumor populations. Our work characterizing transcriptional programs of residual tumors and identifying therapeutically targetable markers could complement ctDNA-based assays in future studies. Following validation in patient samples, these approaches could support trials evaluating therapies directed at residual tumors to evaluate impact on recurrence outcomes.

Given the clinical importance of identifying therapeutic targets, we performed drug target annotation of shared IFN and EMT markers across the residual tumors. We identified several druggable targets, and the targetable markers included key genes from both pathways. As the therapeutic vulnerability of the EMT pathway has been extensively studied, we focused on targeting the IFN signaling subpopulation. We employed a PDX-derived spheroid model to evaluate the efficacy of an EIF2AK2 inhibitor (PKR-IN-C16) and pan-JAK inhibitor (Ruxolitinib) as a monotherapy, and in combination with selected chemotherapies. Though Ruxolitinib and PKR-IN-C16 did not improve the cytotoxicity of combination carboplatin/docetaxel, both drugs effectively inhibited STAT1 phosphorylation and targeted the STAT-responsive population. As these agents target a rare subpopulation, cytotoxicity may not be an appropriate endpoint and their effects on tumor-initiating potential of the STAT-responsive population will need to be evaluated. A phase I/II clinical trial evaluating Ruxolitinib as a monotherapy in metastatic refractory TNBC patients lowered target protein levels but did not meet primary efficacy endpoints (30). However, multiple early-phase trials (INCB018242, NCT03012230) are currently exploring the efficacy of ruxolitinib in combination with chemotherapy agents such as paclitaxel and pembrolizumab to improve treatment response and potentially overcome treatment resistance in breast cancer patients.

## ACKNOWLEDGEMENTS

This work was supported by a P30 Cancer Center Support Grant CA125123 (To C. Kent Osborne), a U54 PDXNet PDX Development and Trials Center grant (NCI U54 CA224076) (to M.T.L.), a Core Facility Support Grant from the Cancer Research and Prevention Initiative of Texas RP220646 (to M.T.L.) and an NCI R33 CA281919 grant (to S.S.Y.). This project was supported by the Cytometry and Cell Sorting Core at Baylor College of Medicine with funding from the CPRIT Core Facility Support Award RP240432 and the NIH (CA125123, OD036336, and OD038251), and the assistance of Joel M. Sederstrom. Data were also generated in part using the Advanced Technology Genomics Core (ATGC), which receives partial support from the National Cancer Institute under grant P30CA016672 to UT MD Anderson. The research reported in this research article was not directly funded through the grant P30CA016672 to UT MD Anderson and is not within the scope of such grant. We thank Dr. Alana Welm and Dr. Chieh-Hsiang Yang for guidance on optimizing the PDX spheroid treatment protocol.

## MATERIALS AND METHODS

### Treatment studies of patient-derived xenografts

Fresh or thawed tumor chunks of BCM-4272, BCM-4013 and BCM-15166 PDX models were implanted into the cleared mammary fat-pad of 3–4-week-old SCID/Bg mice (Inotiv). The tumor volumes were monitored and once they reached ∼150 mm^3^ in size, they were randomized into control and treatment arms. The mice were treated with 50mg/kg of Carboplatin (McKesson, Cat. #740278) and 20mg/kg of Docetaxel (McKesson, Cat. #740688). The combination treatment was administered intraperitoneally once a week for 4 weeks. Tumor sizes and body weight were monitored twice a week, and tumors were harvested after the 4 cycles of treatment and snap frozen in liquid nitrogen for sequencing experiments. Animals used for flow cytometry experiments were monitored and treatment was stopped once the tumors reached 50mm^3^ in size. All animal protocols were reviewed and approved by the Animal Protocol Review committee at the Baylor College of Medicine.

### Fixed single nuclei library preparation and sequencing

Fixed single-nuclei suspensions were processed according to the manufacturer’s instructions for the Chromium Fixed RNA Profiling Reagents kit for Multiplexed Samples (10X Genomics). Briefly, nuclei suspensions were thawed and counted using the Countess II FL Automated Cell Counter (ThermoFisher Scientific) and hybridized overnight with unique WTA Human probe barcodes using the Chromium Fixed RNA Kit, Human Transcriptome (10X Genomics). After hybridization, the samples were pooled, washed, counted, and then loaded onto the Chromium iX (10X Genomics). Subsequently, probes were ligated inside the recovered GEMs and the pre-amplified products were processed for gene expression library generation. The resulting libraries were assessed for size and quality using the Bioanalyzer High Sensitivity DNA Kit (Agilent), and their concentrations were determined using the KAPA SYBR Fast qPCR kit (Roche). Sequencing was performed on the Illumina NovaSeq 6000 instrument (paired-end, dual indexing; read 1: 28 cycles, read 2: 90 cycles).

### Data processing and filtering

The FASTQ files of the sequenced samples were mapped to the GRCh38 reference genome using the Cell Ranger Single Cell software v7.0.1 (10x Genomics). The data were then integrated using the Texas Advanced Computing Center (TACC) supercomputer resources and Cell Ranger (Version 3) was used to generate gene expression counts from the raw FASTQ files. The count matrix of individual samples was used to create a Seurat Object using Seurat v5.4.0 in R v4.2.2. The mitochondrial reads for each sample were visualized and cells with greater than 10% mitochondrial transcripts were excluded from the analysis. The samples from each PDX were merged to create a single Seurat object based on the analysis. We created untreated, residual and a global merged Seurat object for each PDX model. CellCycleScoring function from Seurat was used to assign a quantitative score based on the expression of cell cycle genes to exclude effects of cell cycle in the analyses (47). For untreated and residual Seurat objects, cells with a predicted classification of G2M and S phase were excluded from the analysis using the subset function in Seurat. However, for the global Seurat object of all three PDX, two objects were created for the cycling (G2M and S phase) cells and non-cycling (G1 phase) cells, and both Seurat objects were analyzed independently.

### snRNA-seq clustering and Uniform Manifold Approximation and Projection Visualization

Data normalization, dimensionality reduction and clustering was performed using Seurat v5.4.0. (48). The filtered gene matrices from each merged object were normalized using the NormalizeData function and scaled using ScaleData function. Linear dimensional reduction was performed using the RunPCA function to identify the most significant principal components. An ElbowPlot was used to visualize and determine the number of principal components to use for clustering. For each dataset, the chosen number of principal components were used to perform unsupervised clustering with a resolution of 0.5 using the FindNeighbors and FindClusters functions. Different resolutions were used to perform unsupervised clustering and were examined for clear segregation of clusters to identify suitable parameters. A non-linear dimensional reduction was performed using the RunUMAP function on Seurat to visualize the data. The same number of principal components used to determine clustering were used to calculate the Uniform Manifold Approximation and Projection (UMAP) embedding and the clusters were visualized using a DimPlot. UCell package was used to assign a normalized expression score of the interferon-associated TIC signature to each cell (49). The normalized score was visualized on the UMAPs using the FeaturePlot function.

### Gene set enrichment analysis and Leading Edge Gene analysis

Differentially expressed genes (DEGs) in each Seurat cluster relative to all other clusters were identified using the FindMarkers function in Seurat. The signed -log10 (p-value) was calculated for each gene to determine the direction of change and statistical significance to generate a ranked gene list. The ranked gene list comprising upregulated and downregulated genes were exported as .rnk files for each cluster. Gene set enrichment analysis (GSEA) was performed on the ranked gene list against the MSigDB Hallmark gene set using ClusterProfiler package with Benjamini-Hochberg correction (adjusted p < 0.05).

The analysis was performed for independently for BCM-4272, BCM-4013 and BCM-15166 Seurat objects. Normalized enrichment score (NES) for significantly enriched pathways was compiled into a pathway-by-cluster matrix for each model. The matrices were then merged by pathway to create a combined matrix and pathways that were not significantly enriched in any given cluster were assigned an NES of 0. To compare pathway enrichment across the three models, NES values were converted to Z-scores and pheatmap function was used to visualize the data as a hierarchically clustered heatmap.

Ranked gene lists of residual interferon signaling clusters (BCM-4272_C0, BCM-4013_C4 and BCM-15166_C4) and residual EMT response clusters (BCM-4272_C3, BCM-4013_C5 and BCM-15166_C6) of the non-cycling cells Seurat objects was used to perform Leading Edge gene analysis. GSEA tool on the WebGestalt platform (50) was used to analyze the ranked gene lists against the Hallmark50 database and identify the leading edge genes for Interferon Alpha response, Interferon Gamma response and Epithelial to mesenchymal transition pathways. The gene lists were then used to generate a heatmap comparing the clusters across the three PDX models.

### Intersection of gene lists and Over representation analysis

To assess the overlap of cluster-defining genes across residual interferon clusters and residual EMT clusters, upregulated genes (average log2 fold change > 0) were isolated. Overlap among the marker gene sets were determined using the GeneOverlap function and visualized as an area-proportional Euler diagram using the eulerr package in R. Similarly, the 120 shared interferon signaling genes identified from this analysis was compared with our interferon-associated TIC signature and visualized as a Euler diagram (Fishers exact test was performed to test significance). The overlapping genes were tested for overrepresentation MSigDB Hallmark gene sets using the EnrichR webtool (Benjamini-Hochberg adjusted p-values) (51). Significantly overrepresented pathways (p<0.05) were plotted in R using ggplot2 as horizontal bar charts of - log10 adjusted p-value.

### Drug target identification

Drugs and targets were downloaded from DrugBank version 5.1.97 (PMID: 29126136) and Guide to Pharmacology version 2022.2 (PMID: 34718737). Drugs annotated as “withdrawn” in DrugBank were excluded. We selected only the primary human targets of each drug with a known action. Targets annotated with a mechanism of inducer, activator, agonist, partial agonist, biased agonist, or positive allosteric modulator were excluded. Drugs were separated into those approved by a regulatory agency and then all others. Targets of approved drugs were assigned to tier 1 using the DrugBank class level 4 annotation of ‘‘antineoplastic and immunomodulating agents’’. The targets of all other approved drugs were assigned to tier 2. Drug labels were used to manually assign the targets of approved drugs without a DrugBank class annotation. All targets of experimental drugs were assigned to tier 3. If targets could be assigned to multiple tiers, their final classification was selected as the highest tier (1>2>3).

### Isolation of single cells from PDX tumors

BCM-4272 4M67-GFP PDX tumors were harvested and digested in a gentleMACS Dissociator (Miltenyi Biotec) using 5ml digestion media (phenol-red free DMEM/F12; Corning cat. #16-405-CV, 100mg/ml gentamycin; Worthington Biochemical Corporation cat. #LS004176, 250U/ml Collagenase II; Worthington Biochemical Corporation cat. #LS004174, and 2µg/ml DNase I; STEMCELL Technologies cat. #07900) per 1g of tumor at 37℃. The digested tumor was passed through a 200µM filter and the filter is washed with 10ml of pre-digestion media (phenol-red free DMEM/F12; Corning cat. #16-405-CV and 100mg/ml gentamycin; Worthington Biochemical Corporation cat. #LS004176) and centrifuged at 300g for 1 minute. The supernatant was aspirated and red blood cells were lysed by resuspending the pellet in 9ml of ddH2O for 20 seconds, and 1ml of 10x PBS was added to stop the lysis. The cell suspension was centrifuged at 300g for 1 minute. To further dissociate the cell clumps, the cell pellet is resuspended in TrypLE Express (Gibco, Cat. #12605-010) for 5 minutes and the digestion is stopped by adding 9ml of 1x PBS. The cell suspension was then passed through a 40µM cell strainer.

### Analytical flow cytometry

Single cells from digested BCM-4272 4M67-GFP PDX tumors were centrifuged at 300g for 1 minute and resuspended in HBSS+ (HBSS, Cytiva Life Sciences, Cat. #SH30588 and 2%FBS). The cells are labelled with a BUV395 anti-mouse cocktail [pooled and diluted 1:40: anti–mouse H-2kD (BD Biosciences cat. #742437, RRID: AB_2740780), anti–mouse CD45 (BD Biosciences, cat. #567451, RRID: AB_2916597), anti–mouse CD31 (BD Biosciences, cat. #740231, RRID: AB_2739979), and anti–mouse TER-119 (BD Biosciences, cat. #563827, RRID: AB_2738438)] to exclude mouse cells. Cells were also stained with SYTOX Blue (Invitrogen, Cat. #S34857) at a 1:1000 dilution to determine cell viability. BD LSR-II analyzer was used to perform analytical flow cytometry and statistical differences between cell populations were determined by one-way ANOVA, which was calculated using GraphPad Prism version 9.

### PDX spheroid culture

Spheroids were plated using isolated single cells of BCM-4272 4M67-GFP tumors obtained using the protocol described above. Cells are counted and plated at 5000cells/well (384 well ultra-low attachment plate, Corning, Cat. #3830) in complete MEGM+ media (Lonza, cat. #CC-3153, with supplements, cat. #CC-4136) containing 20 ng/mL basic FGF (Invitrogen, cat. #13256-029), 10 ng/mL EGF (Invitrogen, cat. #PHG0311), 4 µg/mL heparin (Stem Cell Technologies, cat. #07980), and 400 nL/mL B27 (Invitrogen, cat. #17504-044). Matrigel is added to the spheroids on Day 4 at a final concentration of 5%. Spheroids are treated with Ruxolitinib, PKR-IN-C16, Carboplatin or Docetaxel on Day 7 and imaged using the Yokogawa CV8000 5 days post drug treatment. Cell viability of the spheroids was assessed 7 days post treatment using an MTS assay according to the manufacturer’s protocol.

### Protein extraction and JESS Automated Western Blot

Spheroids were collected 48 hours after drug treatment, pooled from multiple wells, washed with cold PBS and pelleted by centrifugation (300g for 5 min at 4℃). Pellets were stored overnight at -80℃ and lysed the following day in 50µl of RIPA buffer with phosphatase and protease inhibitors. Lysis was performed by bead homogenization (50 oscillations/s for 3 min) and lysate was collected after centrifugation (13,000g for 5 minutes at 4℃). Protein concentration was determined using BCA assay according to the manufacturer’s protocol.

Expression of STAT1, pSTAT1, STAT3 and pSTAT3 was evaluated using the ProteinSimple’s Jess Fully Automated Western Blot Analysis (Bio-Techne, cat. #004-650). Samples were prepared under reducing conditions using 1x Master Mix at 95℃ for 5 minutes and loaded at 0.8 mg/ml per sample. A STAT1 antibody (1:100, Cell Signaling Technology, cat. #9172), pSTAT1 Y701 antibody (1:25, Cell Signaling Technology, cat. #9167), STAT3 antibody (1:25, Cell Signaling Technology, cat. #9139) and pSTAT3 Y705 antibody (1:25, Cell Signaling Technology, cat. #9145) was used to evaluate protein expression. A GAPDH antibody (1:100, Cell Signaling Technology, cat. #5174) was included in all the lanes and used for normalization.

## REFERENCES

1. Siegel RL, Kratzer TB, Wagle NS, Sung H, Jemal A. Cancer statistics, 2026. Ca. 2026;76:e70043.

2. Burstein MD, Tsimelzon A, Poage GM, Covington KR, Contreras A, Fuqua SAW, et al. Comprehensive genomic analysis identifies novel subtypes and targets of triple-negative breast cancer. Clin Cancer Res Off J Am Assoc Cancer Res. 2015;21:1688–98.

3. Lehmann BD, Pietenpol JA. Clinical implications of molecular heterogeneity in triple negative breast cancer. Breast Edinb Scotl. 2015;24:S36–40.

4. Bray F, Ferlay J, Soerjomataram I, Siegel RL, Torre LA, Jemal A. Global cancer statistics 2018: GLOBOCAN estimates of incidence and mortality worldwide for 36 cancers in 185 countries. CA Cancer J Clin. 2018;68:394–424.

5. Siddharth S, Sharma D. Racial Disparity and Triple-Negative Breast Cancer in African-American Women: A Multifaceted Affair between Obesity, Biology, and Socioeconomic Determinants. Cancers. Multidisciplinary Digital Publishing Institute; 2018;10:514.

6. Bianchini G, Balko JM, Mayer IA, Sanders ME, Gianni L. Triple-negative breast cancer: challenges and opportunities of a heterogeneous disease. Nat Rev Clin Oncol. 2016;13:674–90.

7. Schmid P, Cortes J, Pusztai L, McArthur H, Kümmel S, Bergh J, et al. Pembrolizumab for Early Triple-Negative Breast Cancer. N Engl J Med. Massachusetts Medical Society; 2020;382:810–21.

8. Sikov WM, Berry DA, Perou CM, Singh B, Cirrincione CT, Tolaney SM, et al. Impact of the Addition of Carboplatin and/or Bevacizumab to Neoadjuvant Once-per-Week Paclitaxel Followed by Dose-Dense Doxorubicin and Cyclophosphamide on Pathologic Complete Response Rates in Stage II to III Triple-Negative Breast Cancer: CALGB 40603 (Alliance). J Clin Oncol. 2015;33:13–21.

9. Dent R, Cortés J, Pusztai L, McArthur H, Kümmel S, Bergh J, et al. Neoadjuvant pembrolizumab plus chemotherapy/adjuvant pembrolizumab for early-stage triple-negative breast cancer: quality-of-life results from the randomized KEYNOTE-522 study. JNCI J Natl Cancer Inst. 2024;116:1654–63.

10. Symmans WF, Wei C, Gould R, Yu X, Zhang Y, Liu M, et al. Long-Term Prognostic Risk After Neoadjuvant Chemotherapy Associated With Residual Cancer Burden and Breast Cancer Subtype. J Clin Oncol Off J Am Soc Clin Oncol. 2017;35:1049–60.

11. Dent R, Trudeau M, Pritchard KI, Hanna WM, Kahn HK, Sawka CA, et al. Triple-negative breast cancer: clinical features and patterns of recurrence. Clin Cancer Res Off J Am Assoc Cancer Res. 2007;13:4429–34.

12. Pogoda K, Niwińska A, Murawska M, Pieńkowski T. Analysis of pattern, time and risk factors influencing recurrence in triple-negative breast cancer patients. Med Oncol Northwood Lond Engl. 2013;30:388.

13. Yu K-D, Zhu R, Zhan M, Rodriguez AA, Yang W, Wong S, et al. Identification of Prognosis-Relevant Subgroups in Patients with Chemoresistant Triple-Negative Breast Cancer. Clin Cancer Res. 2013;19:2723–33.

14. Axelrod ML, Nixon MJ, Gonzalez-Ericsson PI, Bergman RE, Pilkinton MA, McDonnell WJ, et al. Changes in Peripheral and Local Tumor Immunity after Neoadjuvant Chemotherapy Reshape Clinical Outcomes in Patients with Breast Cancer. Clin Cancer Res. 2020;26:5668–81.

15. Stewart RL, Updike KL, Factor RE, Henry NL, Boucher KM, Bernard PS, et al. A Multigene Assay Determines Risk of Recurrence in Patients with Triple-Negative Breast Cancer. Cancer Res. 2019;79:3466–78.

16. Desai A, Yan Y, Gerson SL. Concise Reviews: Cancer Stem Cell Targeted Therapies: Toward Clinical Success. Stem Cells Transl Med. 2019;8:75–81.

17. Lytle NK, Barber AG, Reya T. Stem cell fate in cancer growth, progression and therapy resistance. Nat Rev Cancer. 2018;18:669–80.

18. Li X, Lewis MT, Huang J, Gutierrez C, Osborne CK, Wu M-F, et al. Intrinsic Resistance of Tumorigenic Breast Cancer Cells to Chemotherapy. JNCI J Natl Cancer Inst. 2008;100:672–9.

19. Creighton CJ, Li X, Landis M, Dixon JM, Neumeister VM, Sjolund A, et al. Residual breast cancers after conventional therapy display mesenchymal as well as tumor-initiating features. Proc Natl Acad Sci U S A. 2009;106:13820–5.

20. Wang X, He Y, Li J, Wang T, Fan Z, Ouyang T. Intensive treatment of triple negative breast cancer with residual positive axillary lymph node after neoadjuvant chemotherapy. BMC Womens Health. 2024;24:629.

21. Strahan A, Jin Q, Raghavendra AS, Zakon DB, Grimm M, Hughes ME, et al. Adjuvant capecitabine in patients with triple-negative breast cancer after neoadjuvant chemotherapy⋆. ESMO Open [Internet]. Elsevier; 2025 [cited 2026 Mar 28];10. Available from: https://www.esmoopen.com/article/S2059-7029(25)01437-1/fulltext

22. Souto EP, Gong P, Landua JD, Rajaram Srinivasan R, Ganesan A, Dobrolecki LE, et al. Lineage Tracing and Single-Cell RNA Sequencing Reveal a Common Transcriptional State in Breast Cancer Tumor–Initiating Cells Characterized by IFN/STAT1 Activity. Cancer Res. 2025;85:1390–409.

23. Inayatullah M, Mahesh A, Turnbull AK, Dixon JM, Natrajan R, Tiwari VK. Basal–epithelial subpopulations underlie and predict chemotherapy resistance in triple-negative breast cancer. EMBO Mol Med. Springer Nature; 2024;16:823–53.

24. Lei JT, Dobrolecki LE, Huang C, Srinivasan RR, Vasaikar SV, Lewis AN, et al. Patient-Derived Xenografts of Triple-Negative Breast Cancer Enable Deconvolution and Prediction of Chemotherapy Responses. bioRxiv. 2025;2024.12.09.627518.

25. Sosa MS, Bragado P, Aguirre-Ghiso JA. Mechanisms of disseminated cancer cell dormancy: an awakening field. Nat Rev Cancer. 2014;14:611–22.

26. Savage SR, Yi X, Lei JT, Wen B, Zhao H, Liao Y, et al. Pan-cancer proteogenomics expands the landscape of therapeutic targets. Cell. 2024;187:4389–4407.e15.

27. Pataer A, Swisher SG, Roth JA, Logothetis CJ, Corn P. Inhibition of RNA-dependent protein kinase (PKR) leads to cancer cell death and increases chemosensitivity. Cancer Biol Ther. 2009;8:245–52.

28. Tronel C, Page G, Bodard S, Chalon S, Antier D. The specific PKR inhibitor C16 prevents apoptosis and IL-1β production in an acute excitotoxic rat model with a neuroinflammatory component. Neurochem Int. 2014;64:73–83.

29. Jammi NV, Whitby LR, Beal PA. Small molecule inhibitors of the RNA-dependent protein kinase. Biochem Biophys Res Commun. 2003;308:50–7.

30. Stover DG, Gil Del Alcazar CR, Brock J, Guo H, Overmoyer B, Balko J, et al. Phase II study of ruxolitinib, a selective JAK1/2 inhibitor, in patients with metastatic triple-negative breast cancer. Npj Breast Cancer. Nature Publishing Group; 2018;4:10.

31. Huarte E, Peel M, Juvekar A, Dubé P, Sarah S, Stephens L, et al. Ruxolitinib, a JAK1/JAK2 Selective Inhibitor, Ameliorates Acute and Chronic Steroid-Refractory Gvhd Mouse Models. Immunotherapy. Taylor & Francis; 2021;13:977–87.

32. Robson M, Im S-A, Senkus E, Xu B, Domchek SM, Masuda N, et al. Olaparib for Metastatic Breast Cancer in Patients with a Germline BRCA Mutation. N Engl J Med. Massachusetts Medical Society; 2017;377:523–33.

33. Wei LY, Zhang XJ, Wang L, Hu LN, Zhang XD, Li L, et al. A Six-Epithelial–Mesenchymal Transition Gene Signature May Predict Metastasis of Triple-Negative Breast Cancer. OncoTargets Ther. 2020;13:6497–509.

34. Li X, Strietz J, Bleilevens A, Stickeler E, Maurer J. Chemotherapeutic Stress Influences Epithelial–Mesenchymal Transition and Stemness in Cancer Stem Cells of Triple-Negative Breast Cancer. Int J Mol Sci. 2020;21:404.

35. Chen Y-C, Sahoo S, Brien R, Jung S, Humphries B, Lee W, et al. Single-cell RNA-sequencing of migratory breast cancer cells: discovering genes associated with cancer metastasis. The Analyst. 2019;144:7296–309.

36. Kim C, Gao R, Sei E, Brandt R, Hartman J, Hatschek T, et al. Chemoresistance Evolution in Triple-Negative Breast Cancer Delineated by Single Cell Sequencing. Cell. 2018;173:879–893.e13.

37. Zaidi MR. The Interferon-Gamma Paradox in Cancer. J Interferon Cytokine Res. 2019;39:30–8.

38. Liu X. The paradoxical role of IFN-γ in cancer: Balancing immune activation and immune evasion. Pathol Res Pract. 2025;272:156046.

39. Jacobo Jacobo M, Donnella HJ, Sobti S, Kaushik S, Goga A, Bandyopadhyay S. An inflamed tumor cell subpopulation promotes chemotherapy resistance in triple negative breast cancer. Sci Rep. 2024;14:3694.

40. Weichselbaum RR, Ishwaran H, Yoon T, Nuyten DSA, Baker SW, Khodarev N, et al. An interferon-related gene signature for DNA damage resistance is a predictive marker for chemotherapy and radiation for breast cancer. Proc Natl Acad Sci. Proceedings of the National Academy of Sciences; 2008;105:18490–5.

41. Erkan EP, Hämäläinen E, Kolikova J, Nikupaavola T, Sajnani K, Kuc K, et al. Epithelial interferon-stimulated gene programs modulate chemotherapy sensitivity in colorectal cancer via EPSTI1. Oncogene. Nature Publishing Group; 2026;1–16.

42. Winterhoff BJN, Girnius N, Liu M, Kang J, Shetty M, Martinez-Gakidis MA, et al. Tumor Cells Enriched for Interferon and Inflammatory Programs Pre-Exist in High Grade Serous Ovarian Cancer and are Proportionately Significantly Increased Post Chemotherapy [Internet]. bioRxiv; 2025 [cited 2025 Aug 26]. page 2025.06.24.661404. Available from: https://www.biorxiv.org/content/10.1101/2025.06.24.661404v1

43. Lv N, Gao Y, Guan H, Wu D, Ding S, Teng W, et al. Inflammatory mediators, tumor necrosis factor-α and interferon-γ, induce EMT in human PTC cell lines. Oncol Lett. 2015;10:2591–7.

44. Yeh Y-H, Hsiao H-F, Yeh Y-C, Chen T-W, Li T-K. Inflammatory interferon activates HIF-1α-mediated epithelial-to-mesenchymal transition via PI3K/AKT/mTOR pathway. J Exp Clin Cancer Res CR. 2018;37:70.

45. Tseng P-C, Chen C-L, Lee K-Y, Feng P-H, Wang Y-C, Satria RD, et al. Epithelial-to-mesenchymal transition hinders interferon-γ-dependent immunosurveillance in lung cancer cells. Cancer Lett. 2022;539:215712.

46. Shaw JA, Page K, Wren E, de Bruin EC, Kalashnikova E, Hastings R, et al. Serial Postoperative Circulating Tumor DNA Assessment Has Strong Prognostic Value During Long-Term Follow-Up in Patients With Breast Cancer. JCO Precis Oncol. 2024;8:e2300456.

47. Kowalczyk MS, Tirosh I, Heckl D, Rao TN, Dixit A, Haas BJ, et al. Single-cell RNA-seq reveals changes in cell cycle and differentiation programs upon aging of hematopoietic stem cells. Genome Res. 2015;25:1860–72.

48. Hao Y, Hao S, Andersen-Nissen E, Mauck WM, Zheng S, Butler A, et al. Integrated analysis of multimodal single-cell data. Cell. 2021;184:3573–3587.e29.

49. Andreatta M, Carmona SJ. UCell: Robust and scalable single-cell gene signature scoring. Comput Struct Biotechnol J. 2021;19:3796–8.

50. Elizarraras JM, Liao Y, Shi Z, Zhu Q, Pico AR, Zhang B. WebGestalt 2024: faster gene set analysis and new support for metabolomics and multi-omics. Nucleic Acids Res. 2024;52:W415–21.

51. Chen EY, Tan CM, Kou Y, Duan Q, Wang Z, Meirelles GV, et al. Enrichr: interactive and collaborative HTML5 gene list enrichment analysis tool. BMC Bioinformatics. 2013;14:128.

