## Supplementary material for "Therapeutically Targetable IFN- And EMT-Associated Genes Are Induced in Residual Triple-Negative Breast Cancer Xenografts Following Combination Carboplatin/Docetaxel Treatment": Suplementary figures

### SUPPLEMENTARY FIGURES

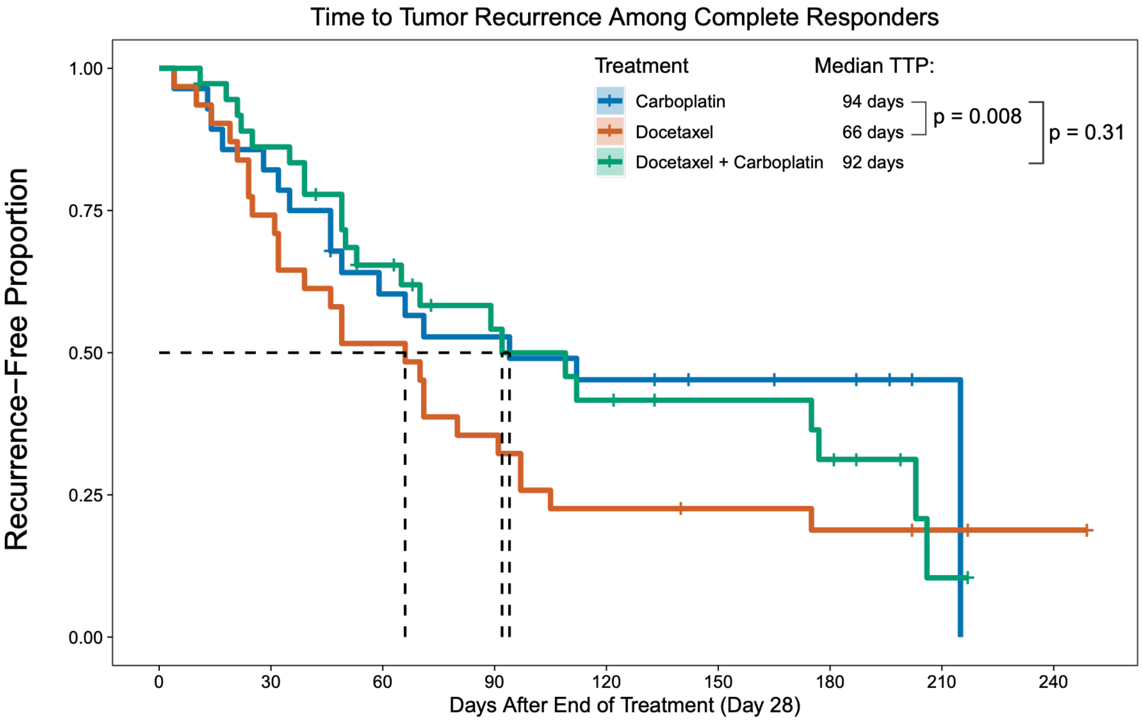


Number at Risk

| | 0 | 30 | 60 | 90 | 120 | 150 | 180 | 210 | 240 |
|---|---|---|---|---|---|---|---|---|---|
| Carboplatin | 28 | 23 | 16 | 14 | 12 | 8 | 7 | 1 | 0 |
| Docetaxel | 31 | 23 | 16 | 11 | 7 | 6 | 5 | 2 | 1 |
| Docetaxel + Carboplatin | 37 | 31 | 20 | 13 | 10 | 8 | 6 | 1 | 0 |

Days After End of Treatment (Day 28)

**Supp Figure 1. Patient information and time-to-recurrence data.** Kaplan-Meier curves showing recurrence-free proportion for tumors that achieved complete response (non-palpable) at Day 28 across treatment groups. P-values are from stratified log-rank tests with stratification by PDX models and data was collected from experiments across 25 PDX models.

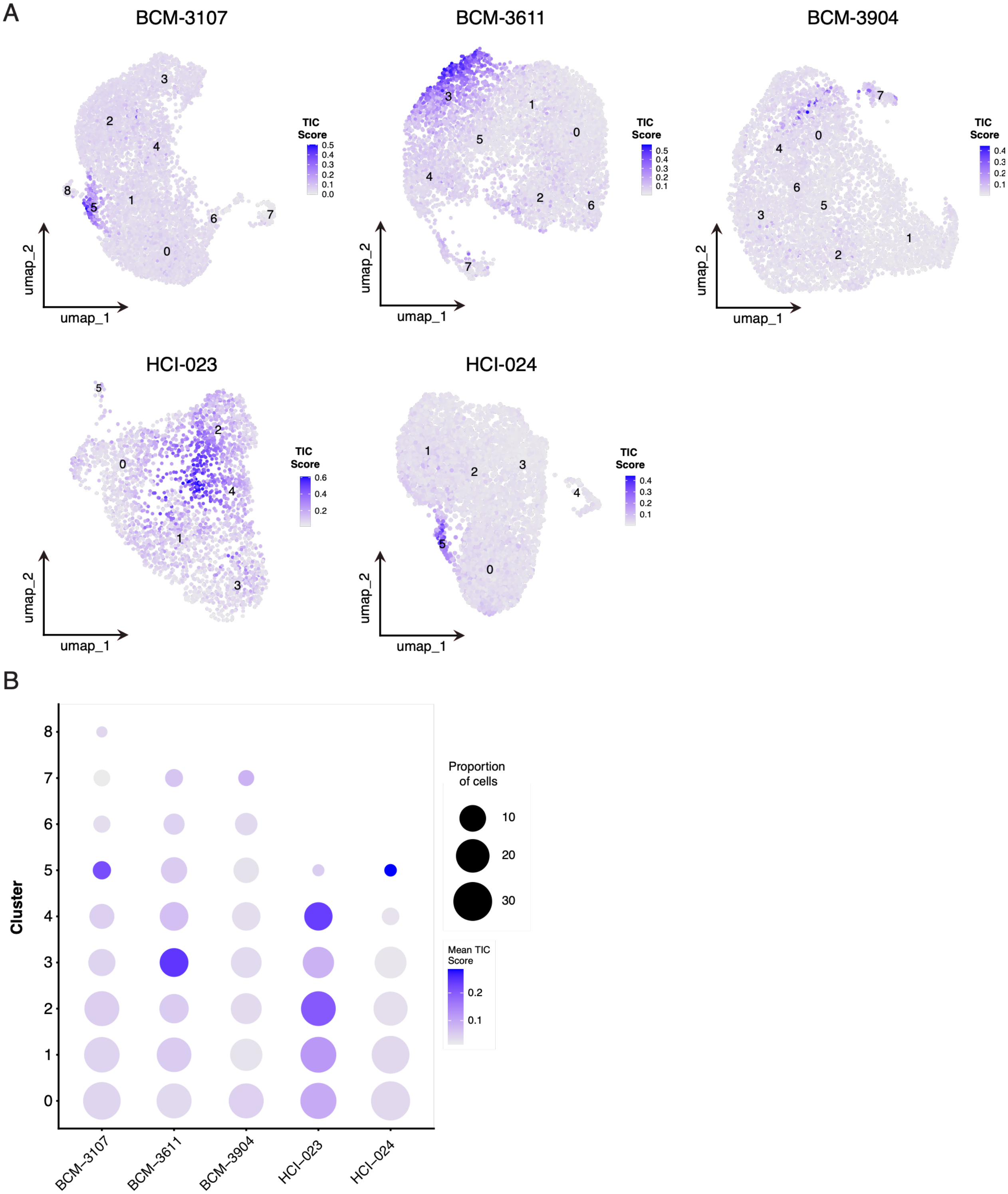


**Supp Figure 2. IFN-associated TIC signature is enriched in subset of cells across other TNBC PDX models.** A) Feature plots depicting the normalized expression of TIC signature in treatment naïve tumors of BCM-3107, BCM-3611, BCM-3904, HCI-023 and HCI-024. B) Dotplot with color indicating the mean TIC score and size denoting the percentage of cells in each cluster.

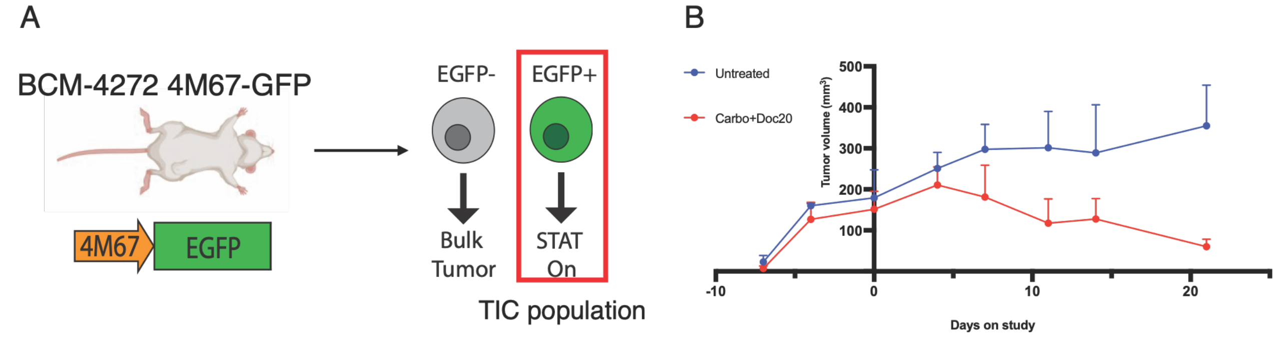


**Supp Figure 3. STAT reporter labels for tumor-initiating cells.** A) Schematic illustrating the BCM-4272:4M67-GFP PDX models. B) Growth curves of combination chemotherapy treatment study.

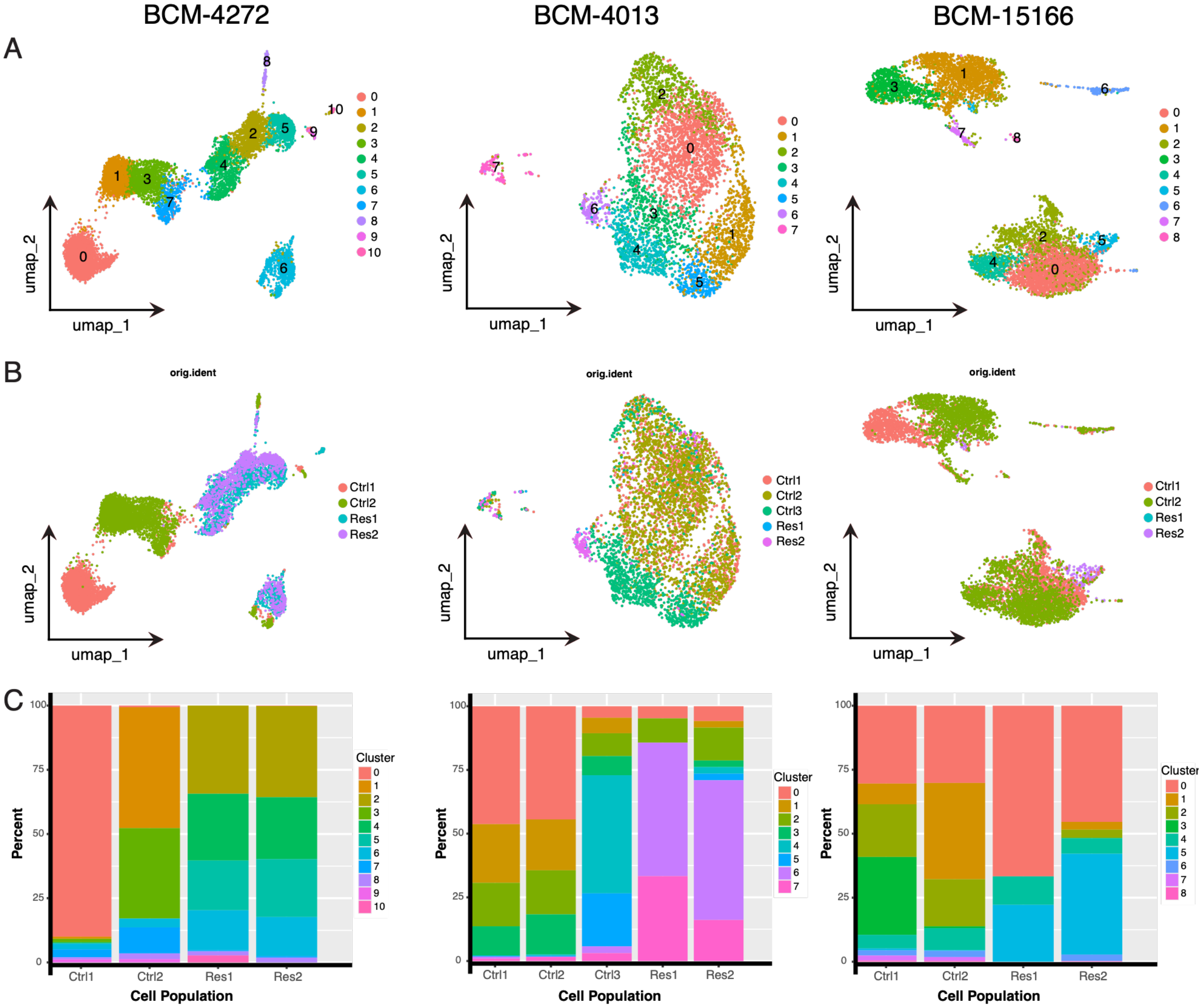



D

| Cluster | Ctrl 1 | Ctrl 2 | Res 1 | Res 2 |
| --- | --- | --- | --- | --- |
| **0** | 89.96 | 0.66 | 0.00 | 0.15 |
| **1** | 0.84 | 47.05 | 0.00 | 0.00 |
| **2** | 0.00 | 0.00 | 34.33 | 35.53 |
| **3** | 1.37 | 35.11 | 0.00 | 0.00 |
| **4** | 0.38 | 0.13 | 26.00 | 24.06 |
| **5** | 0.08 | 0.00 | 19.36 | 22.56 |
| **6** | 2.29 | 3.42 | 15.55 | 15.22 |
| **7** | 3.05 | 10.13 | 0.45 | 0.60 |
| **8** | 0.84 | 2.23 | 1.60 | 1.87 |
| **9** | 1.18 | 1.29 | 0.00 | 0.00 |
| **10** | 0.00 | 0.00 | 2.71 | 0.00 |

| Cluster | Ctrl 1 | Ctrl 2 | Ctrl 3 | Res 1 | Res 2 |
| --- | --- | --- | --- | --- | --- |
| **0** | 46.27 | 44.43 | 4.51 | 4.76 | 5.81 |
| **1** | 23.02 | 19.96 | 6.10 | 0.00 | 2.58 |
| **2** | 17.06 | 17.29 | 8.94 | 9.52 | 12.90 |
| **3** | 11.43 | 15.74 | 7.52 | 0.00 | 2.58 |
| **4** | 0.24 | 0.49 | 46.37 | 0.00 | 2.58 |
| **5** | 0.24 | 0.31 | 20.80 | 0.00 | 2.58 |
| **6** | 0.79 | 0.22 | 2.67 | 52.38 | 54.84 |
| **7** | 0.95 | 1.55 | 3.09 | 33.33 | 16.13 |

| Cluster | Ctrl 1 | Ctrl 2 | Res 1 | Res 2 |
| --- | --- | --- | --- | --- |
| **0** | 30.41 | 30.18 | 66.67 | 45.39 |
| **1** | 8.10 | 37.58 | 0.00 | 3.00 |
| **2** | 20.58 | 18.42 | 0.00 | 3.23 |
| **3** | 30.41 | 0.69 | 0.00 | 0.23 |
| **4** | 5.34 | 8.58 | 11.11 | 5.99 |
| **5** | 0.71 | 0.33 | 22.22 | 39.40 |
| **6** | 2.05 | 2.41 | 0.00 | 2.53 |
| **7** | 1.94 | 1.43 | 0.00 | 0.00 |
| **8** | 0.46 | 0.38 | 0.00 | 0.23 |

**Supp Figure 4. Analysis of cycling cells also show residual tumors identified by unique clusters.** A) Uniform manifold Approximation and Projection for visualization of merged cycling cells of BCM-4272, BCM-4013 and BCM-15166. B) Sample identity overlayed over the UMAP. C) Proportion of cells in each cluster illustrated in a stacked bar plot. D) Table depicting percentage of cells in each cluster.

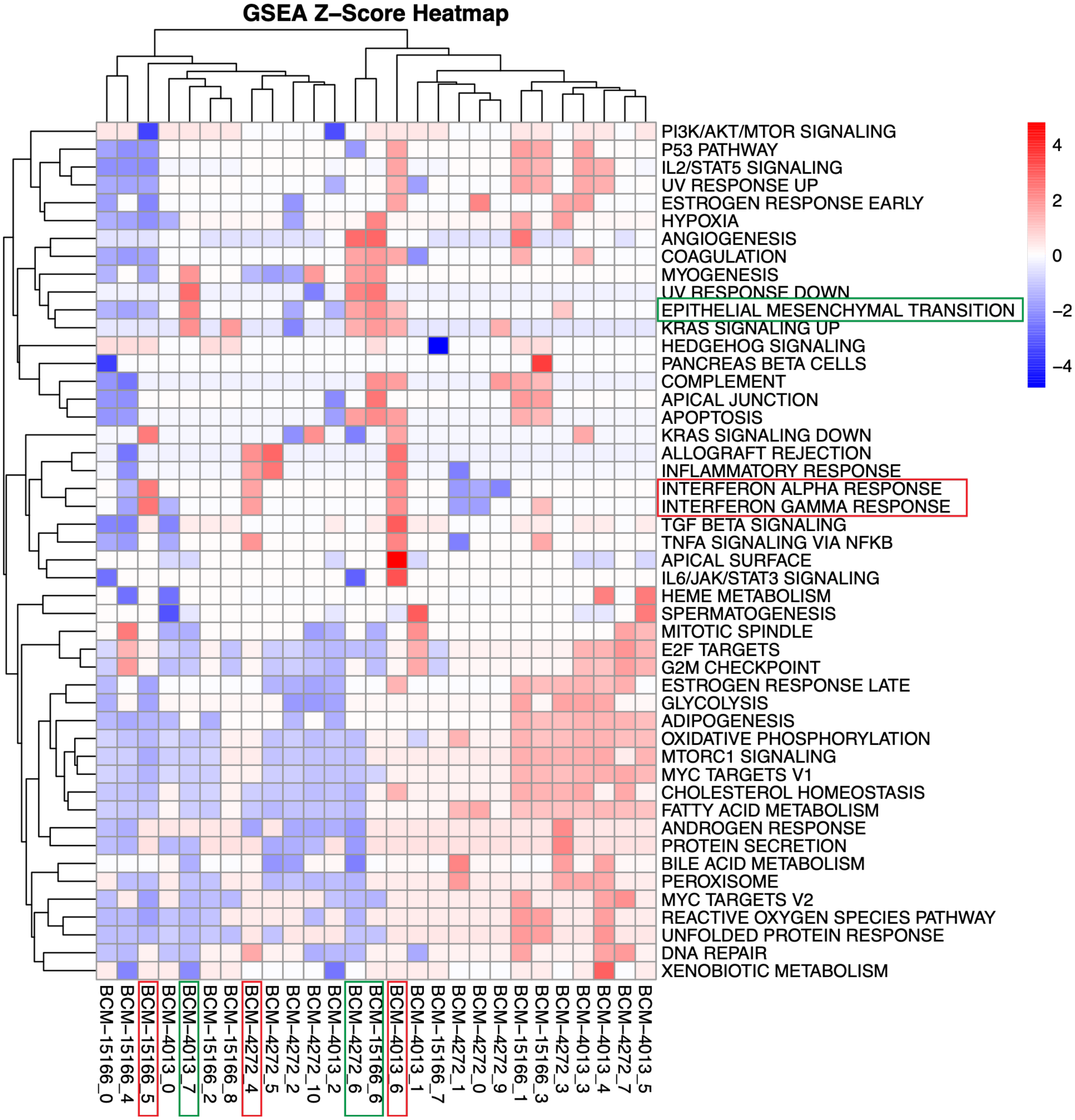


**Supp Figure 5. Gene set enrichment analysis of cycling cells.** Heatmap visualization of clusters across the three PDX models showing pathway level changes of Hallmark 50 pathways. Boxes indicating the clusters enriched for interferon alpha and interferon gamma response pathways.
